# LncRNA *BCAR4* Safeguards Trophoblast Functions Through Sequestration of miR-100-3p

**DOI:** 10.64898/2026.12.28.777076

**Authors:** Indira Bag, Sapana Rani, Himadri Devvanshi, Pallavi Kshetrapal

**Affiliations:** BRIC-Translational Health Science and Technology Institute, Faridabad 121001, Haryana, India

**Keywords:** *BCAR4*, miR-100-3p, *NUP43*, Trophoblast, Proliferation, Migration, Angiogenesis, Inflammation, TNF-α, Transcription, Sponging, Preeclampsia

## Abstract

The placenta depends on dynamic trophoblast functions to sustain pregnancy, yet impaired trophoblast activity and placental dysfunction contribute to preeclampsia (PE), a major cause of maternal and fetal morbidity and mortality worldwide. However, underlying mechanisms remain poorly understood. Placental transcriptomics reported dysregulated long non-coding RNAs (lncRNAs) in PE. Among them, *BCAR4* was downregulated, but its potential involvement in PE was unknown. Here, we identified *BCAR4* as a key regulator of trophoblast activity. *BCAR4* depletion inhibits trophoblast proliferation, migration, and angiogenesis, while promoting apoptosis, oxidative stress, and inflammatory responses. Integrating transcriptomics and small RNA profiling revealed that *BCAR4* controlled trophoblast functions by sequestering miR-100-3p microRNA (miRNA), preserving *NUP43* expression. Depletion of *BCAR4* resulted in trophoblast dysfunction and inflammation by modulating miR-100-3p activity. Co-transfection experiments demonstrated that increased *BCAR4* expression rescued miR-100-3p-mediated defects. These findings identify *BCAR4* as a critical regulator of trophoblast functions and a potential therapeutic avenue in PE.

## Introduction

Protein-coding sequences constitute only ∼1.5–2% of the human genome, while transcription occurs across nearly 75% of the genome, revealing an extensive repertoire of non-coding RNAs (ncRNAs) with potential regulatory functions (1). Among them, long non-coding RNAs (lncRNAs) are RNA molecules greater than 200 nucleotides (nt) in length that lack protein-coding potential. Emerging evidence indicates that they play an important role in gene expression by regulating transcription, post-transcriptional processes, chromatin modification, and translation and are involved in diverse cellular processes (2,3). Accumulating insights from diverse developmental systems have revealed the central role of lncRNAs in shaping cell fate and regulating key developmental processes (4–7). LncRNAs are implicated in various diseases, including cancers, neurological disorders, and placental disorders (8–12). Another class of noncoding RNA, microRNAs (miRNAs) are small RNAs with a length of 18–25 nt that affect gene expression by specifically binding to the 3 -untranslated regions (3’-UTR) of target genes and are aberrantly expressed in different cancers and pathophysiological conditions, including PE (13–17). One of the major regulatory roles of lncRNAs is to function as competitive endogenous RNAs (ceRNAs), acting as decoys to sponge miRNAs, and regulate gene expression (18).

During mammalian development, the placenta is a transient organ that orchestrates maternal–fetal communication, supports fetal growth through oxygen and nutrient exchange, endocrine signalling, and regulates immune tolerance at the maternal–fetal interface (19–21). The development and function of the placenta rely on tightly regulated trophoblast lineage dynamics, encompassing controlled proliferation, differentiation, migration, invasion, and angiogenesis, which together establish placental homeostasis and support fetal growth and pregnancy success (22,23). However, impaired placentation is a major contributor to pregnancy complications, in which aberrant trophoblast function is a key determinant of placental dysfunction (22).

Preeclampsia (PE) is one of the multisystem pregnancy disorders that usually develops after 20 weeks of pregnancy and is associated with severe hypertension, reduced fetal blood flow, reduced mother’s blood supply, and proteinuria (24–27). It is a major cause of maternal and fetal morbidity and mortality, and it affects worldwide 3%–5% of pregnancies (28). The exact pathogenesis of PE is not fully understood, although prior reports have identified multiple contributing factors, including reduced trophoblast proliferation, migration, and invasion; excessive apoptosis; impaired remodelling of spiral arteries; systemic inflammation; and placental insufficiency (27,29,30). Therefore, an in-depth understanding of the underlying molecular mechanisms is necessary to identify effective therapeutic targets for PE. Evidence indicates that lncRNAs are differentially expressed in PE and contribute to impaired trophoblast migration and invasion (31–35). Previous studies highlight the critical role of the lncRNA– miRNA regulatory axis in controlling trophoblast functions in PE, including *MALAT1*, *WT1-AS*, *PAXIP-AS1* and *UNC5C-AS1* lncRNAs, which regulate trophoblast functions via miR-206/IGF-1, miR-186-5p/CADM2, miR-210-3p/BDNF and miR-148a-3p/EMP1 axes, respectively (31,36–38).

Currently, *Breast cancer anti-estrogen resistance 4* (*BCAR4*) is a lncRNA, located on chromosome 16p13.13, which was found to be downregulated in PE by transcriptomic analysis of patient placental samples from the POP study, a prospective cohort study at the Rosie Hospital, Cambridge (UK) (12). Importantly, *BCAR4* shows relatively high physiological expression in placental tissue, particularly in trophoblast cells. *BCAR4* was first identified in breast cancer as a regulator of anti-estrogen resistance and tumour progression (39). Subsequent studies have shown that *BCAR4* promotes tumour cell survival by driving malignant cellular behaviours, suppressing apoptosis, and regulating several signalling pathways in multiple cancers (40–43). Furthermore, elevated *BCAR4* expression has been associated with poor clinical prognosis across various cancers, suggesting its potential as a predictive biomarker (44–46). Given the similarities between trophoblast functions and tumour metastasis, dysregulation of *BCAR4* may contribute to impaired transcriptional regulation of genes involved in trophoblast cell proliferation, migration, angiogenesis, and inflammation, as well as placental pathologies, including PE. However, its precise role in trophoblast functions and placental development is largely unexplored.

In this study, we investigated the functional interplay between *BCAR4* lncRNA and miR-100-3p in trophoblast cells. To date, no well-established studies have specifically reported a role for miR-100-3p in placental disorders. We report that silencing of *BCAR4* markedly increased miR-100-3p levels in JEG-3 trophoblast cells. Functionally, *BCAR4* depletion and miR-100-3p overexpression independently impaired trophoblast proliferation and migration while increasing inflammatory responses. In contrast, *BCAR4* overexpression showed opposite effects and rescued the phenotypes induced by *BCAR4* knockdown or miR-100-3p overexpression. Mechanistically, we identified NUP43, a component of the nucleoporin complex, as a downstream target of miR-100-3p, which mediates trophoblast functions, although its potential contribution to placental disorders has not yet been reported. Therefore, these findings collectively establish that *BCAR4* lncRNA maintains trophoblast functions and inflammatory signalling, and acts as a molecular sponge for miR-100-3p, thereby regulating NUP43 expression and uncovering a previously unrecognised *BCAR4*/miR-100-3p regulatory mechanism implicated in tightly regulated and dynamic trophoblast activities.

## Results

### *BCAR4* lncRNA localises in the nucleus of JEG-3 mammalian placental cells

To investigate the role of *BCAR4*, its subcellular localisation was examined in mammalian placental cell line JEG-3 (late-stage trophoblast). Nuclear and cytoplasmic RNA was isolated by subcellular fractionation of JEG-3 cells and analysed by real-time quantitative reverse transcription PCR (qRT-PCR) (Figure 1A). The purity of the fractionated RNA was assessed using *Histone 3* and *Tubulin alpha* as nuclear and cytoplasmic controls, respectively. Our data reveal that *BCAR4* lncRNA was predominantly localised to the nucleus (Figure 1B), indicating that *BCAR4* may play a key role in the transcriptional regulation of genes involved in trophoblast function and placental development.

**Figure 1:**
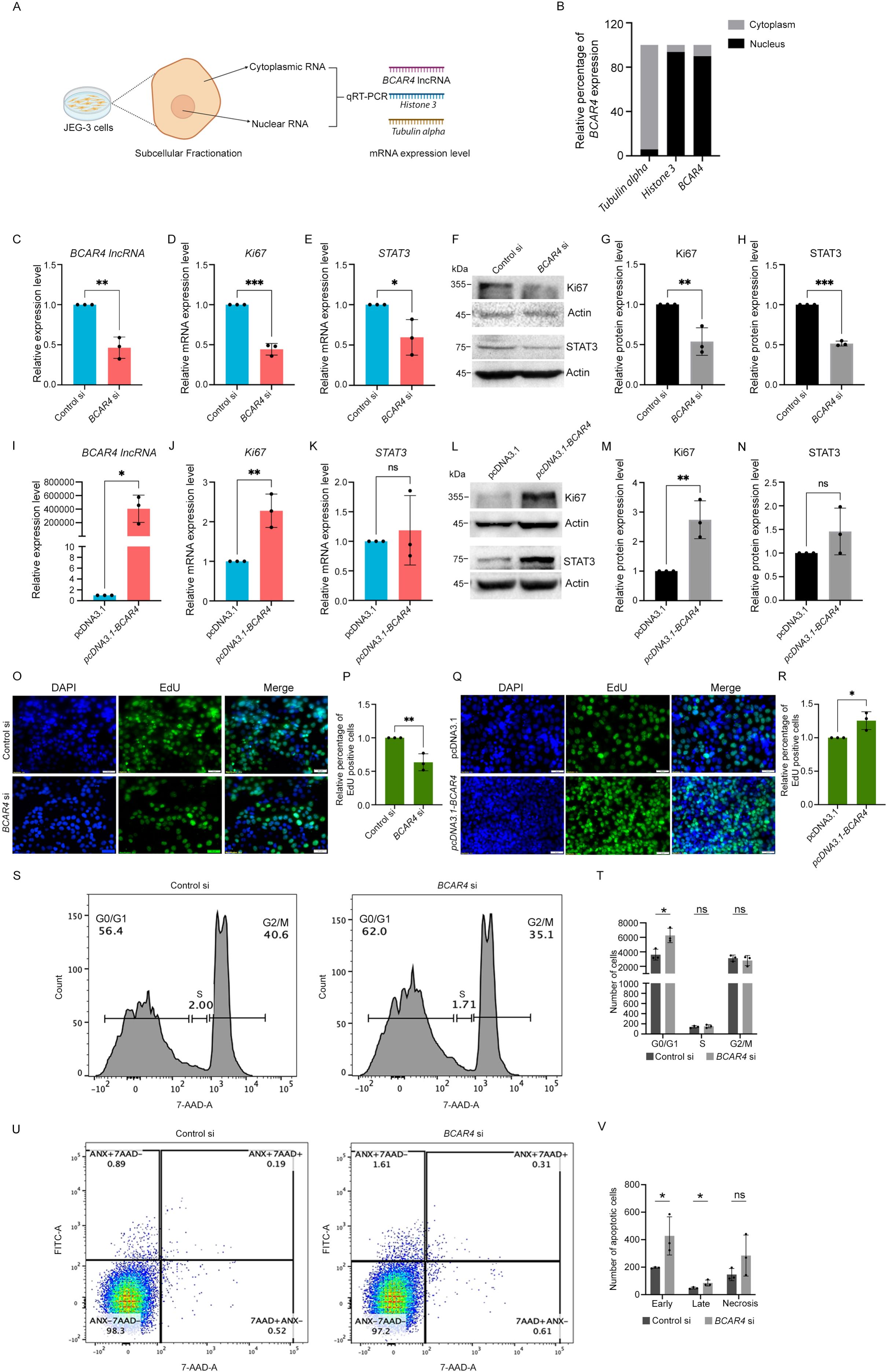
*BCAR4* lncRNA is highly enriched in the nucleus of JEG-3 cells, and depletion of it reduces cell proliferation, while overexpression enhances cell proliferation. (A) Schematic representation of subcellular fractionation of JEG-3 cells. The diagram was made using BioRender (https://BioRender.com). (B) The subcellular localisation of *BCAR4* lncRNA in JEG-3 cells was assessed by cell fractionation assays. H3, nucleus marker; Tubulin-α, cytoplasm marker. (C) Knockdown efficiency of *BCAR4* was detected after siRNA treatment for 24 h compared to the control by qRT-PCR in JEG-3 cells. *HPRT* is a reference gene. n=3 independent biological replicates. (D) Detection of mRNA expression level of *Ki67* and (E) *STAT3* by qRT-PCR. n=3 independent biological replicates. (F) Western blotting of total protein lysates from control si and *BCAR4* si-treated cells showing protein expression of Ki67 (top) and STAT3 (bottom) with Actin as loading control. Western blotting was performed for n=3 independent biological replicates with similar results. One representative experiment was presented. (G) Quantification of protein expression of Ki67 and (H) STAT3 from n=3 independent biological replicates. (I) Overexpression of *BCAR4* was detected after *pcDNA3.1-BCAR4* plasmid transfection for 24 h in JEG-3 cells by qRT-PCR compared to control *pcDNA3.1*. HPRT was used as a reference gene. n=3 independent biological replicates. (J) mRNA expression level of *Ki67* and (K) *STAT3*, n=3 independent biological replicates were detected by qRT-PCR. (L) Western blotting of total lysates from both control *pcDNA3.1* and *pcDNA3.1-BCAR4* transfected cells showing protein expression of Ki67 (top) and STAT3 (bottom). Actin was used as a loading control. n=3 independent biological replicates with similar results. One representative experiment was shown. (M) Protein expression level of Ki67 and (N) STAT3 was quantified from n=3 independent biological replicates. (O) Control si and *BCAR4* si-treated cells were stained with EdU, and images were captured on an Olympus IX83 fluorescence microscope using 20X objectives. Scale bar 50μm. (P) Relative percentage of EdU positive cells in *BCAR4* si was plotted compared to control si. (Q) Images of EdU assay were showing from *pcDNA3.1* and *pcDNA3.1-BCAR4*-transfected cells. (R) Relative percentage of EdU-positive cells in cells transfected with *pcDNA3.1-BCAR4* compared to control. (S) Cell-cycle analysis by flow cytometry on cells transfected with control si or *BCAR4* si for 24 h. Cells were fixed and stained with 7-AAD-A. Frequency histograms of cell-cycle phases (G0/G1, S, G2/M) were shown in both control siRNA and *BCAR4* siRNA. (T) Graph represents the counts of cell numbers present in each cell cycle phase (G0/G1, S, G2/M). n=3 independent biological replicates. (U) Apoptosis analysis using Annexin-V assay with flow cytometry on cells transfected with control si or *BCAR4* si. (V) Graph represents the number of apoptotic cells. n=3 independent biological replicates. In all graphs, Data are represented as mean ± SD from *n* = 3 biological replicates. *P*-values were analysed by a two-tailed unpaired *t*-test. \**P* value <0.05, \*\**P* value <0.01, \*\*\**P* value <0.001, ns=not significant.

### *BCAR4* lncRNA promotes trophoblast cell proliferation

Cellular proliferation is a major part of normal placental growth and development. To investigate the role of *BCAR4* lncRNA in cell proliferation, JEG-3 cell lines were subjected to knockdown and overexpression *in vitro*. Knockdown of *BCAR4* lncRNA showed a significant reduction in expression of *BCAR4* transcript compared to control (Figure 1C). Cytotoxicity evaluated by MTT assay did not show any significant changes in *BCAR4* depletion (Figure S1A).

The impact of *BCAR4* depletion on proliferation markers revealed a significant decrease of approximately 50% in *Ki67* expression, a marker of proliferation (47), as well as a similar marked reduction in *Signal transducer and activator of transcription 3* (*STAT3*) expression, a key signalling molecule involved in proliferation and migration (48–50) (Figure 1D and E). Subsequently, *BCAR4* knockdown led to approximately 50% reductions in both Ki67 and STAT3 protein expression, as confirmed by western blotting (Figure 1F-H). To further elucidate *BCAR4*’s role, *BCAR4* was overexpressed in JEG-3 cells, revealing significantly elevated *BCAR4* expression (Figure 1I). Moreover, the MTT assay showed no cytotoxicity (Figure S1B). Successful transfection of clones was confirmed by EGFP fluorescence imaging and qRT-PCR of mRNA expression compared with the no-transfection control (Figure S1C and D). Interestingly, overexpression of *BCAR4* resulted in significantly increased Ki67 expression at both the mRNA and protein levels compared with the vector control (Figure 1J, L and M). However, neither mRNA nor protein expression of STAT3 changed following *BCAR4* overexpression (Figure 1K, L and N).

Finally, to functionally validate the effect on cell proliferation, we performed a 5-ethynyl-2’-deoxyuridine (EdU) assay. *BCAR4* knockdown resulted in a ∼50% reduction in EdU-positive cells compared to control, indicating a significant impairment in DNA synthesis and cell proliferation (Figure 1O and P). In contrast, overexpression of *BCAR4* showed a significant increase in EdU incorporation (Figure 1Q and R). Altogether, these findings demonstrate that *BCAR4* lncRNA promotes trophoblast cell proliferation, and its depletion impairs proliferative capacity.

### Depletion of *BCAR4* lncRNA induces apoptosis and cell cycle arrest in trophoblast cells

Consistent with its effect on cell proliferation, *BCAR4* depletion led to cell cycle arrest in JEG-3 cells. Flow cytometry analysis revealed a significant accumulation of cells in the G_0_/G_1_ phase and a reduction in the number of cells entering S phase, indicating impaired cell cycle progression (Figure 1S and T). Moreover, *BCAR4* knockdown significantly increased both early and late apoptosis (Figure 1U and V).

Reactive oxygen species (ROS) have been reported to be key mediators of apoptosis under pathophysiologic conditions; thus, intracellular ROS levels were evaluated using the DCFH-DA assay in JEG-3 cells. Reduction of the *BCAR4* expression significantly increased ROS production (Figure S2A and B). In addition, *BCAR4* knockdown significantly decreased endothelial nitric oxide synthase (*eNOS*) expression (Figure S2C), where nitric oxide (NO) signalling via eNOS is essential for trophoblast migration and the remodelling of uterine spiral arteries. Together, its depletion disrupts redox balance and cell survival, potentially mimicking the pathological environment observed in preeclampsia (51).

### Downregulation of *BCAR4* lncRNA attenuates cell migration of placental cells

Cellular migration is crucial for proper placental formation. Therefore, to investigate whether *BCAR4* lncRNA has a role in cellular migration, we performed wound healing assay following knockdown or overexpression of *BCAR4* in JEG-3 cells. *BCAR4* knockdown significantly reduced cellular migration (Figure 2A), whereas its overexpression had no observable effect (Figure 2B). This finding was further validated by transwell assay, that showed > 50% reduced migration in *BCAR4* knockdown compared to controls (Figure 2C). In contrast, *BCAR4* overexpression reversed this effect (Figure 2D). Taken together, these results indicate that *BCAR4* lncRNA regulates cellular migration and may be involved in angiogenesis.

**Figure 2:**
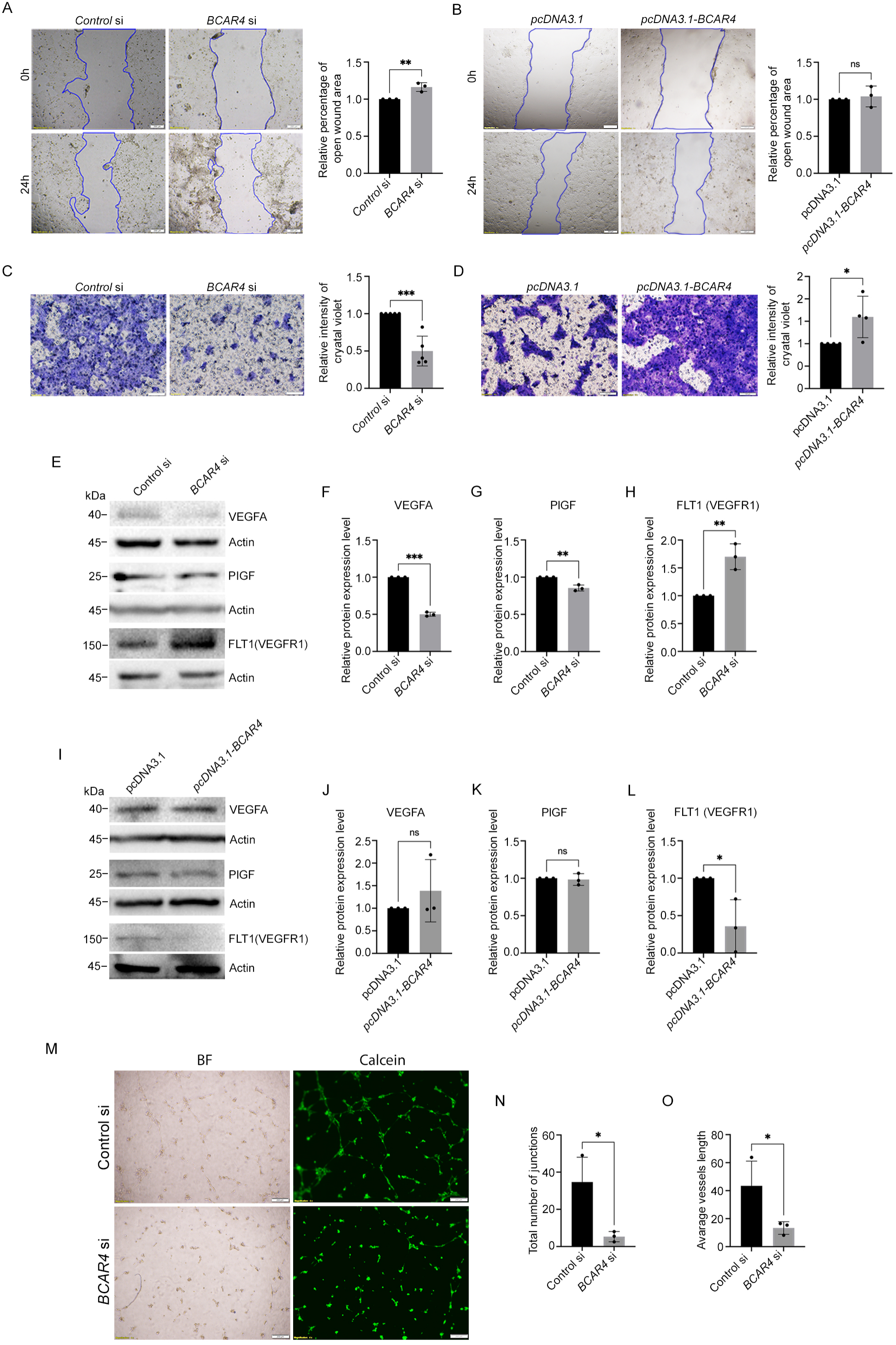
Knockdown of *BCAR4* lncRNA reduces cellular migration and angiogenesis in JEG-3 cells. (A) Wound healing assay images at 0 h and 24 h, alongside measurement of the relative percentage of open wound area in JEG-3 cells treated with control siRNA and *BCAR4* siRNA. n=3 independent biological replicates. (B) Images of wound healing assay at 0 h and 24 h, and measurements of relative percentage of open wound area after transfection of control *pcDNA3.1* and *pcDNA3.1-BCAR4* in JEG-3 cells from n= 3 biological replicates. (C) Transwell assay for cell migration in control si and *BCAR4* si-treated cells, with measurements of relative intensity of crystal violet in *BCAR4* si-treated cells compared to control si. n=5 biological replicates, and (D) in control *pcDNA3.1* and *pcDNA3.1-BCAR4* transfected cells, accompanied by quantitative analysis of the relative intensity of crystal violet. n=4 independent biological replicates. (E) Western blotting showing the protein expression level of VEGFA, PlGF and VEGFR1 or FLT1, after control si and *BCAR4* si treatment. Actin was used as a loading control. n=3 independent biological replicates. One representative experiment was presented. (F) Quantification of protein expression of VEGFA, (G) PlGF, and (H) FLT1(VEGFR1) after *BCAR4* knockdown compared to control from n=3 independent biological replicates. (I) Protein expression of VEGFA, PlGF, and FLT1 (VEGFR1) after overexpression of *BCAR4* was analysed by western blot, with Actin as a loading control. One representative image for each protein was shown from n=3 biological experiments. (J) Relative densitometry quantification of VEGFA, (K) PlGF, and (L) FLT1(VEGFR1) after treatment of *pcDNA3.1* and *pcDNA3.1-BCAR4* plasmids in cells. (M) Tube formation assay showing the morphology of tubes formed by HUVEC treated control si or *BCAR4* si (n=3). Images were taken with a 40X objective on an Olympus IX83 fluorescence microscope (N) Total number of junctions, and (O) average vessel length were measured using AngioTool after treatment with control si and *BCAR4* si in HUVEC cells. In all graphs, data are represented as two-tailed unpaired t-test, with the calculated mean ± SD and *P* values. \**P* value <0.05, \*\**P* value <0.01, \*\*\**P* value <0.001, ns=not significant.

### *BCAR4* lncRNA is required for angiogenesis

Inadequate spiral artery remodelling due to abnormal trophoblast migration can cause placental insufficiency and pregnancy-related disorders like PE (52,53). Knockdown of *BCAR4* significantly decreased both mRNA transcript and protein levels of Vascular Endothelial Growth Factor A (VEGFA) and Placental Growth Factor (PlGF), and elevated Fms-related tyrosine kinase 1 (FLT1) in JEG-3 cells (Figure 2E-H, and S3A-C). Moreover, significantly increased FLT1/VEGFA and FLT1/PlGF ratios at both mRNA and protein levels suggested a pro-angiogenic imbalance (Figure S3D-G). Whereas overexpression of *BCAR4* showed opposite changes (Figure 2I-L). Furthermore, to support the idea that *BCAR4* promotes angiogenesis, the effect of *BCAR4* downregulation on tube formation in HUVECs was assessed. *BCAR4* depletion disrupted tube formation, reduced total junctions and average tube length (Figure 2M-O), suggesting that *BCAR4* reduction impairs angiogenesis.

### *BCAR4* lncRNA is necessary to regulate a dynamic range of gene expression

To investigate the underlying mechanisms of the observed cellular phenotypes and to uncover the transcriptional changes associated with *BCAR4*, a total transcriptome analysis was performed in JEG-3 cells under control and *BCAR4* knockdown conditions. Principal component analysis (PCA) revealed a notable transcriptional difference between the two groups (Figure S4). Hierarchical clustering heat map of top 50 genes further demonstrated pronounced differences in mRNA expression profiles between control and *BCAR4* knockdown conditions (Figure 3A). Further differentially expressed genes (DEGs) analysis and volcano plot displayed 1131 downregulated and 1196 upregulated genes in depletion of *BCAR4* compared to the control (FDR < 0.05 and Figure 3B, Table S1). Subsequently, Kyoto Encyclopedia of Genes and Genomes (KEGG) analysis showed that the downregulated genes were enriched in pathways related to the cell cycle, lysosome, amino acid metabolism, pyruvate metabolism, glycoxylate and decarboxylate metabolism, insulin signalling pathway, ribosome biogenesis, etc. In contrast, upregulated genes were predominantly associated with apoptosis, signalling pathways of Tumor

**Figure 3:**
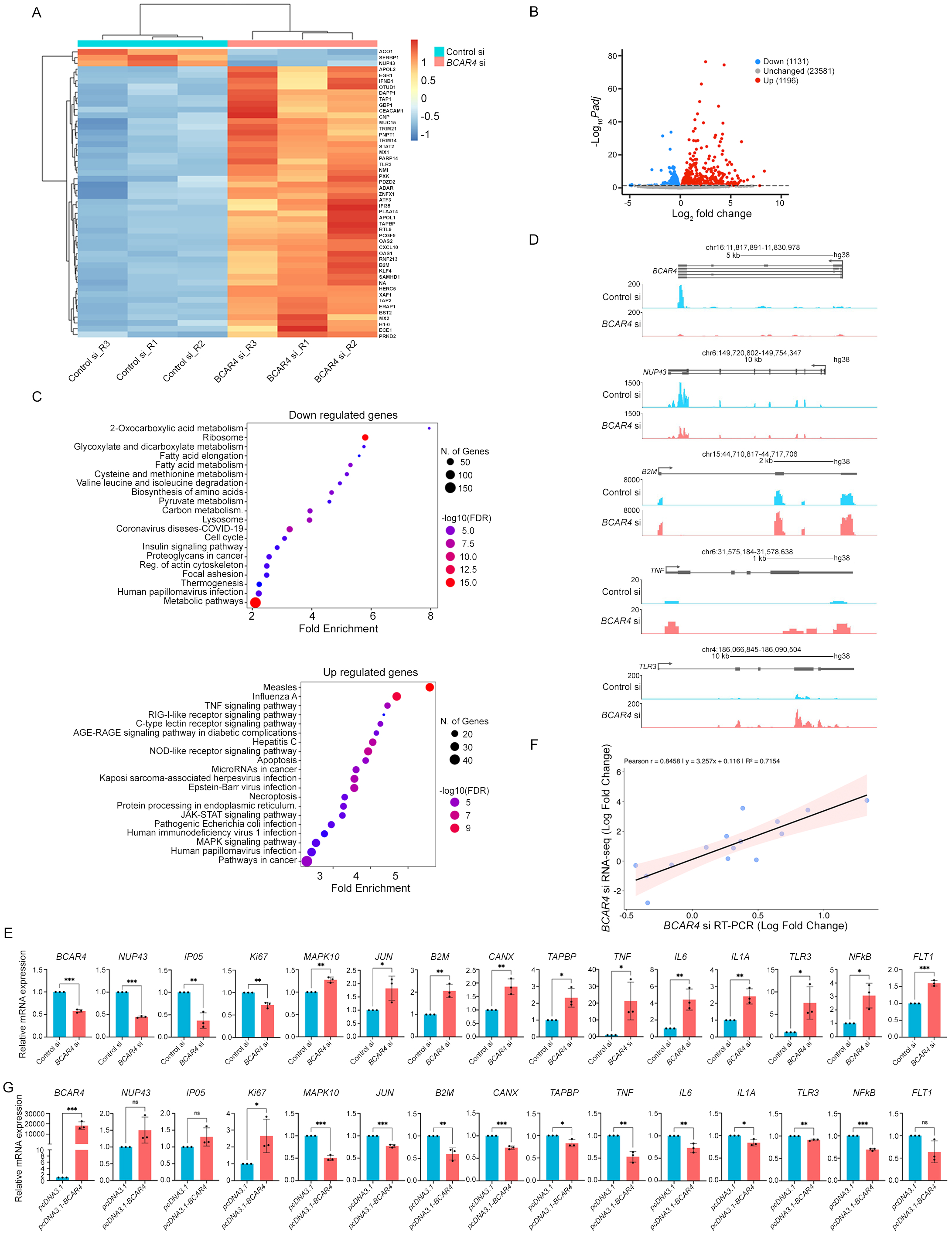
RNA-seq analysis identified transcripts affected by *BCAR4* lncRNA. (A) RNA-seq heatmap showing hierarchical clustering of the top 50 genes’ expression in the *BCAR4* targeted siRNA-treated groups compared to the control non-targeted siRNA-treated group in JEG-3 cells. (B) Volcano plot showing differentially expressed genes (DEGs) upon *BCAR4* depletion compared to control. Statistically significant changes include 1196 upregulated genes (red) and 1131 downregulated genes (blue) using *FDR* < 0.05. Unchanged genes are indicated in grey. (C) KEGG analysis of the downregulated genes (top) and upregulated genes (bottom) in depletion of *BCAR4* relative to control. (D) Example screenshots of *BCAR4* depletion, downregulated *NUP43*, and upregulated *B2M*, *TNF*α*, and TLR3* are shown for one representative biological replicate group. (E) The relative expression of *BCAR4* and 15 DEGs were validated by qRT-PCR in control and *BCAR4* knockdown groups. (F) Pearson correlation of fold change of DEGs validated by qRT-PCR (x-axis) with the data obtained from the RNA-seq (y-axis) after knockdown of *BCAR4* lncRNA compared to control. (G) qRT-PCR analysis showing the relative expression of 15 genes, including *BCAR4,* after overexpressing *BCAR4* after transfecting *pcDNA3.1-BCAR4* compared to the control *pcDNA3.1* plasmid in JEG-3 cells. Data are represented as mean ± SD from *n* = 3 biological replicates, and *P* values were analysed by unpaired *t*-test (two-tailed) (\**P* < 0.05, \*\**P* < 0.01, \*\*\**P* < 0.001, ns=not significant).

Necrosis Factor-alpha (TNF-α), Mitogen-Activated Protein Kinase (MAPK) and innate immune responses (Figure 3C). Notably, visual inspection revealed that depletion of *BCAR4* lncRNA, resulted in suppression of nucleoporin complex component *NUP43*, along with increased expression of MHC complex component *Beta-2 microglobulin* (*B2M*), immune response mediator *TNF-*α, and *Toll-like receptor 3* (*TLR3*) (Figure 3D). Efficient *BCAR4* depletion in these samples was confirmed and RNA-seq results were validated by qRT-PCR for 15 representative DEGs. Consistent with transcriptomic data, *BCAR4* depletion significantly downregulated *NUP43*, *IPO5*, and *Ki67*, while upregulating *MAPK10*, *JUN*, *B2M*, *CANX*, *TAPBP, TNF*α, *IL6*, *IL1A*, *TLR3*, *NF*κ*B*, and *FLT1* (Figure 3E) compared to control. The Pearson correlation plot showed a strong concordance between the RNA-seq data and qRT-PCR results (Figure 3F), thereby validating the robustness of the transcriptomic findings. In contrast to *BCAR4* knockdown, *BCAR4* overexpression did not significantly alter either *NUP43* or *IPO5* mRNA expression; however, it markedly increased *Ki67* levels, while significantly downregulating immune response-associated and *MAPK* pathway genes (Figure 3G). Collectively, these results suggested that *BCAR4* acts as a positive regulator of trophoblast-associated genes while repressing the expression of genes involved in inflammatory signalling pathways.

### *BCAR4* lncRNA negatively regulates miR-100-3p expression

LncRNAs are known to regulate gene expression through multiple mechanisms, and importantly, one of them is by sponging miRNAs, thereby preventing miRNA-mediated suppression of their target transcripts (18). Therefore, to explore the regulatory mechanism of *BCAR4* lncRNA, miRNA profiling by small RNA-sequencing (sRNA-seq) was performed in control and *BCAR4*-knockdown JEG-3 cells. The PCA plot revealed a distinct separation between control and *BCAR4-*depleted samples (Figure S5). We found that depletion of *BCAR4* results in upregulation of 18 miRNAs and downregulation of 17 miRNAs (FDR < 0.1 and Figure 4A, Table S2). To identify which of the upregulated miRNAs could directly bind to *BCAR4* lncRNA, bioinformatic analyses using two tools, miRanda and RNAhybrid, predicted high-affinity binding sites for miR-100-3p within the *BCAR4* transcript (Figure 4B). The miR-100-3p expression was assessed using qRT-PCR following *BCAR4* knockdown. Consistent with the miRNA-seq data, miR-100-3p expression was significantly increased upon *BCAR4* depletion (Figure 4C). Conversely, *BCAR4* overexpression led to a significant decrease in miR-100-3p expression, confirming that *BCAR4* negatively regulates miR-100-3p (Figure 4D).

**Figure 4:**
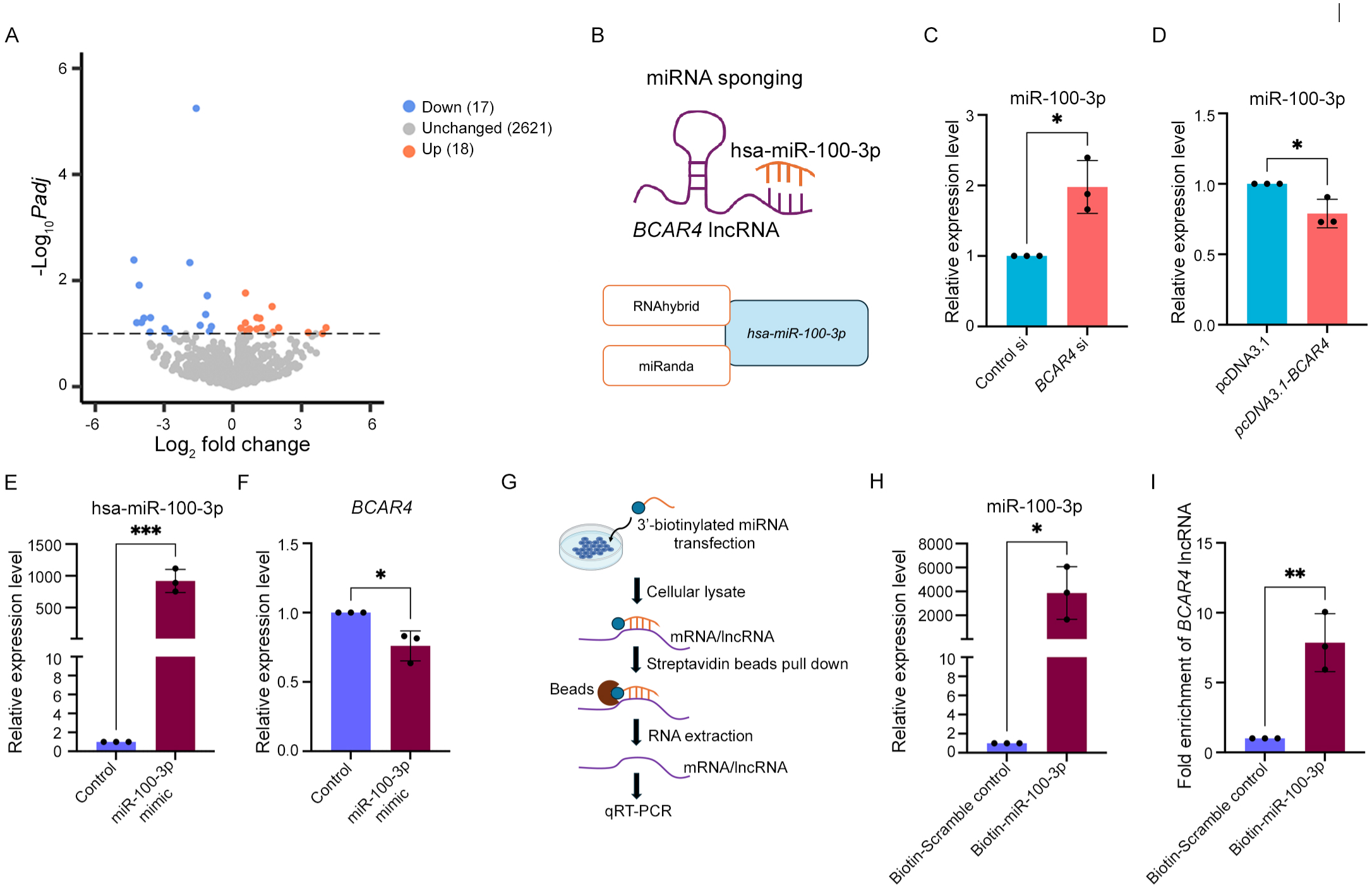
*BCAR4* lncRNA sponges miR-100-3p by directly associating with it in JEG-3 cells. (A) Volcano plot showing differentially expressed miRNAs from miRNA-seq data after *BCAR4 knockdown*. Blue colour represents the 17 downregulated and orange colour indicates 18 upregulated miRNAs, where grey colour indicates unchanged expression of miRNAs upon BCAR4 knockdown. (B) Schematic model of sponging of lncRNA with miRNA (top), RNAhybrid and miRanda showing that miR-100-3p is a common predicted direct target of *BCAR4* (bottom). (C) Relative expression of miR-100-3p was validated by qRT-PCR in *BCAR4* si-treated cells compared to control si treatment (n=3). (D) Overexpression of *BCAR4* showing the relative expression of miR-100-3p by qRT-PCR. (E) After transfection of miR-100-3p mimic in JEG-3 cells, showing relative expression of miR-100-3p and (F) *BCAR4*. (G) Schematic diagram of the methodology of the biotin-labelled miRNA-affinity pull-down assay to identify direct association with mRNA or lncRNA. (H) Relative expression of miR-100-3p from the input samples after transfection of biotin-labelled scramble control and biotin-labelled miR-100-3p in JEG-3 cells. (I) The graph represents the enrichment of *BCAR4* lncRNA with the biotin-labelled miR-100-3p than the scramble control. The error bars indicate the standard deviation (SD) from n=3 independent biological replicates. A two-tailed unpaired *t*-test analysed P-values. \**P* value <0.05, \*\**P* value <0.01, \*\*\**P* value <0.001.

Further, transfection of miR-100-3p mimic and its scramble control in JEG-3 cells resulted in a significant increase in miR-100-3p expression in mimic-transfected cells compared to controls (Figure 4E). Importantly, *BCAR4* expression levels were markedly reduced following miR-100-3p overexpression, suggesting a reciprocal regulatory relationship between miR-100-3p and *BCAR4*, thereby linking this axis to the pathophysiological context of PE (Figure 4F).

We performed RNA pull-down assay in JEG-3 cells, which demonstrated a significantly high enrichment of *BCAR4* following pull-down with the biotinylated miR-100-3p compared to the scramble control, confirming a direct physical interaction between miR-100-3p and *BCAR4* lncRNA (Figure 4G-I). Furthermore, we carried out cellular fractionation followed by qRT-PCR and confirmed that miR-100-3p is localised in both the nucleus and the cytoplasm in JEG-3 cells (Figure S6A), as previous studies reported that miRNAs were able to associate with both coding and noncoding RNAs in the nucleus (54,55). Therefore, together these findings reveal that *BCAR4* may regulate miR-100-3p, thereby modulating downstream signalling pathways involved in trophoblast function.

### miR-100-3p reduces cell proliferation and migration of trophoblasts

To determine the functions of miR-100-3p in placental development and function, JEG-3 cells were transfected with a miR-100-3p mimic and a scramble control. No cytotoxicity was observed in the MTT assay (Figure S6B). Notably, Ki67 was significantly reduced in mimic-transfected cells compared to controls at both the mRNA transcript and protein levels (Figure 5A-C). Consistently, EdU incorporation was significantly decreased following miR-100-3p overexpression, indicating reduced DNA synthesis (Figure 5D and E). Further, FACS analysis revealed that miR-100-3p mimic–transfected cells showed increased proportions of early- and late-apoptotic cells (Figure 5F and G).

**Figure 5:**
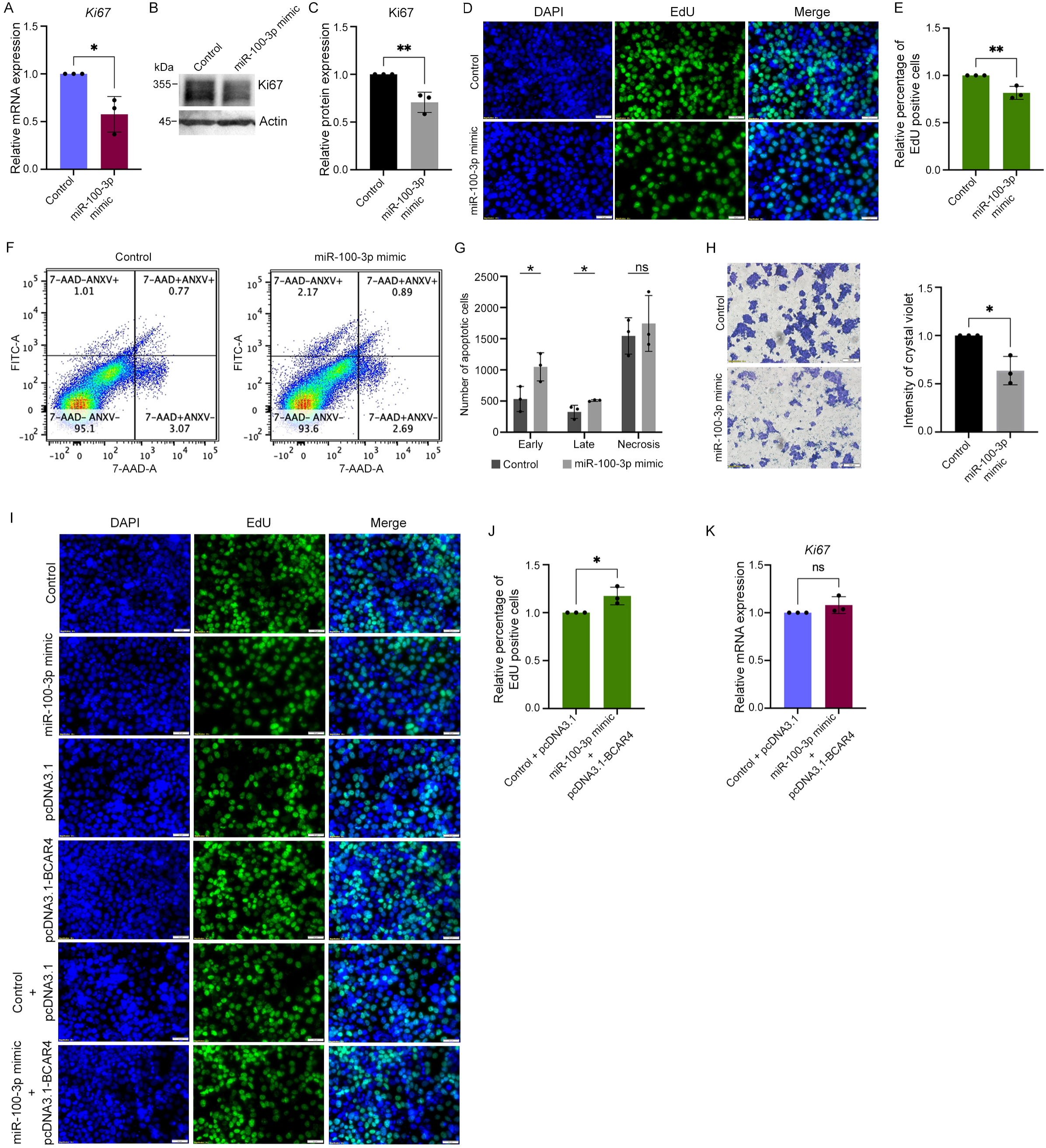
Overexpression of miR-100-3p reduces trophoblast cell proliferation and migration, while promoting apoptosis. (A) Graph represents the relative mRNA expression of *Ki67* after transfection of miR-100-3p mimic in JEG-3 cells compared to control by qRT-PCR (n=3). (B) Western blotting showing the Ki67 protein level after transfecting miR-100-3p mimic. One representative gel image was shown. (C) Graph represents the relative protein expression from n=3 independent biological replicates. (D) Images of EdU assay in control and miR-100-3p mimic were captured using an Olympus IX83 fluorescence microscope with a 20X objective. Scale bar 50μm. (E) Graph represents the relative percentage of EdU-positive cells in miR-100-3p mimic-transfected cells compared to control. (F) FACS analysis was shown in control and miR-100-3p mimic-transfected cells, (G) along with the quantitative analysis of the number of apoptotic cells in early, late and necrosis (n=3). (H) Transwell assay after overexpression of miR-100-3p compared to control, alongside the intensity of crystal violet was plotted in control and mimic from n=3 different biological replicates. (I) Images of EdU assay were shown after overexpression of miR-100-3p, overexpression of *BCAR4* lncRNA and co-transfection of both miR-100-3p mimic with *BCAR4* lncRNA, along with the respective controls. Scale bar 50μm. (J) Graph represents the relative percentage of EdU positive cells after co-transfection of both miR-100-3p mimic with *BCAR4* compared to control (n=3). QRT-PCR showed (K) Relative mRNA expression of *Ki67* in co-transfected cells from n=3 independent replicates. Error bars in all graphs were represented as the mean ± SD from n=3 biological replicates. *P*-values were analysed by an unpaired *t*-test (two-tailed). \**P* value <0.05, \*\**P* value <0.01, \*\*\**P* value <0.001, ns=not significant.

Additionally, to assess the impact of miR-100-3p on trophoblast cell migration, wound healing assay, showed a significant reduction in migratory capacity in miR-100-3p mimic-transfected cells (Figure S6C and D). This finding was further validated by a transwell assay, in which fewer cells migrated after mimic transfection than control (Figure 5H).

However, because overexpression of *BCAR4* had the opposite effect on cellular proliferation compared with the miR-100-3p mimic, an alternative approach was employed by co-transfecting *a BCAR4* plasmid with a miR-100-3p mimic into JEG-3 cells. As expected, overexpression of *BCAR4* rescued the inhibitory effects of miR-100-3p on cellular proliferation by significantly increasing EdU incorporation and rescuing *Ki67* mRNA levels in co-transfected cells (Figure 5I-K). These findings indicate that *BCAR4* functions as a molecular sponge for miR-100-3p, thereby contributing to the maintenance of trophoblast proliferation and migration.

### miR-100-3p directly targets a component of the nucleoporin complex NUP43

miRNAs generally exert their regulatory functions by binding to the 3’-UTR of mRNAs, thereby suppressing their gene expression. TargetScan bioinformatics tool identified 3179 potential targets. To identify the downstream effectors of *BCAR4-miR-100-3p* regulatory axis, genes that were both significantly downregulated upon *BCAR4* knockdown and were also predicted to be targets of miR-100-3p were examined. Among these, *NUP43*, a potential target of miR-100-3p, was followed up for validation (Figure 6A). The expression of NUP43, at both the mRNA and protein levels, was evaluated after transfecting JEG-3 cells with the miR-100-3p mimic. NUP43 levels were significantly reduced in mimic compared to control (Figure 6B-D), and this reduction was positively correlated with *BCAR4* depletion (Figure 6E and F). In contrast, overexpression of *BCAR4* did not alter the protein level of NUP43 (Figure S7A, B). Furthermore, to validate *NUP43* as the direct target of miR-100-3p, luciferase reporter constructs were engineered containing either a potential wild-type binding site for miR-100-3p within the 3’-UTR of *NUP43* or a mutant harbouring altered miR-100-3p binding sequences (Figure 6G). Dual luciferase assay performed in JEG-3 cells significantly decreased luciferase activity in WT-*NUP43* but not Mut-*NUP43* (Figure 6H and I) when co-transfected with miR-100-3p mimic. These results strongly support that miR-100-3p directly targets *NUP43* mRNA and modulates its expression in trophoblast cells.

**Figure 6:**
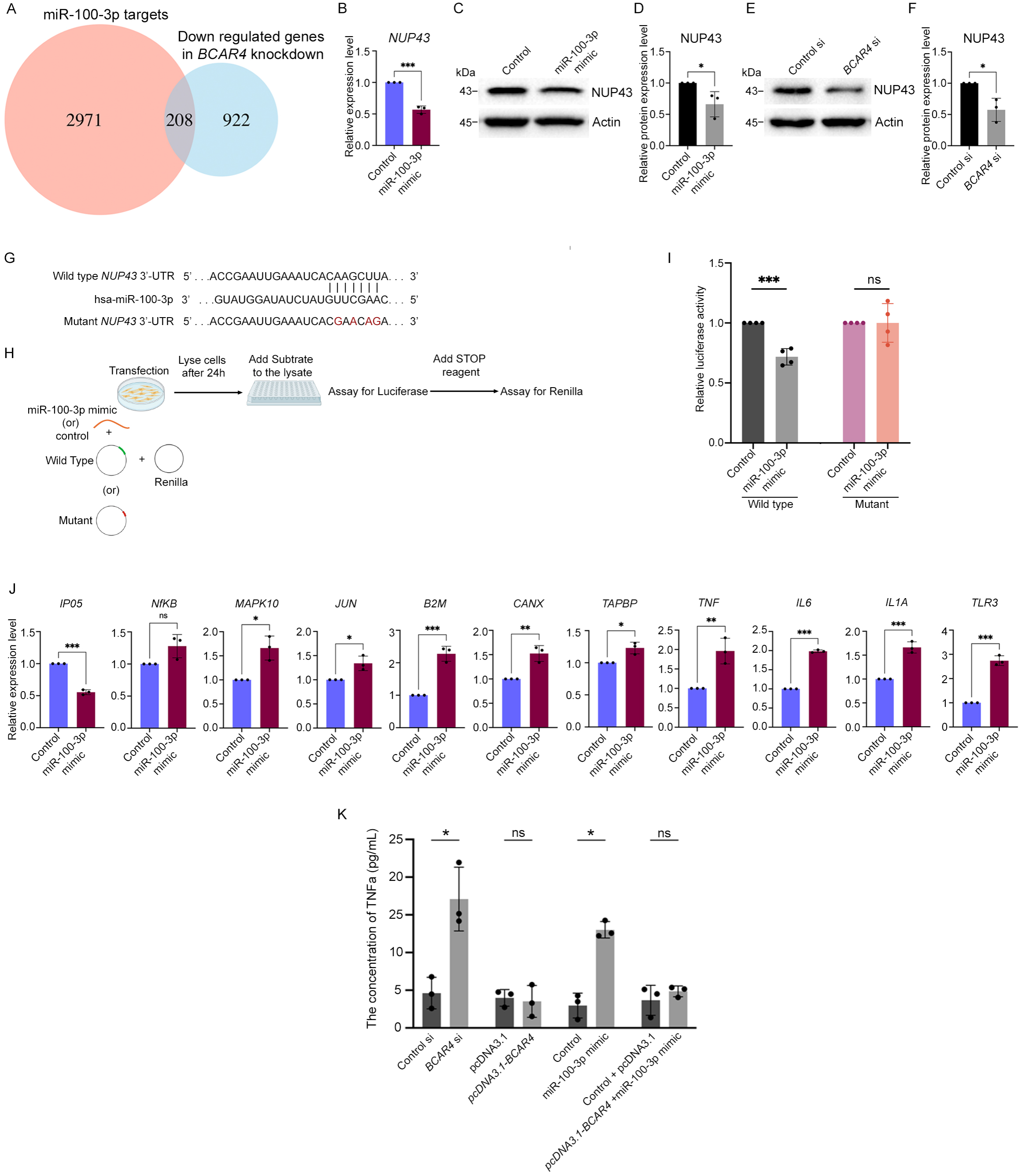
*BCAR4* lncRNA regulate *NUP43* by acting as a sponge for miR-100-3p and regulates transcription of inflammatory cytokines. (A) Venn diagram showing the common targets between the down-regulated protein-coding genes in *BCAR4* knockdown RNA-seq data and the targets of miR-100-3p predicted by TargetScan. (B) The graph shows the relative mRNA expression of *NUP43* by qRT-PCR across three biological replicates (n=3) after treatment with either the control or the miR-100-3p mimic in JEG-3 cells. (C) Western blotting showing protein expression of NUP43 after overexpression of miR-100-3p mimic. Representative image from one replicate was presented. Actin was used as a loading control. (D) Graph represents the relative densitometry quantification of NUP43 after overexpression of miR-100-3p mimic from three biological replicates (n=3). (E) Protein expression of NUP43 after knocking down *BCAR4* was shown along with an Actin loading control. (F) Relative protein expression was plotted from three (n=3) interdependent biological replicates. The error bars indicate the mean ± SD. A (two-tailed) unpaired *t*-test calculated P-values. \**P* value <0.05, \*\**P* value <0.01, \*\*\**P* value <0.001, ns=no significant. (G) Binding site for miR-100-3p was located at the position 328-335 of the 3’-UTR of the *NUP43* gene. The wild-type and mutated sites in the seed sequence were shown. (H) Schematic diagram showing the luciferase assay protocol. (I) Relative luciferase activity was measured in cells co-transfected with control or miR-100-3p mimic and wild-type-*NUP43* 3’-UTR or mutant-*NUP43* 3’-UTR. The assay was performed with four biological replicates (n=4). (J) qRT-PCR was showing the relative mRNA expression of genes after overexpression of miR-100-3p mimic compared to control in JEG-3 cells. Experiments were repeated in triplicate (n=3). (K) TNFα secretion from culture supernatants of control and transfected cells as measured by ELISA. Data are presented as mean ± SD from three independent replicates (n=3). \**P* value <0.05, \*\**P* value <0.01, \*\*\**P* value <0.001, ns=not significant (two-tailed unpaired *t*-test).

Having established that *BCAR4* lncRNA acts as a molecular sponge for miR-100-3p, a subset of genes differentially expressed following *BCAR4* knockdown was examined if they were putative targets of miR-100-3p. qRT-PCR after miR-100-3p mimic transfection reduced IP05 expression, which was previously identified as a target of *NUP43* (56) (Figure 6J). Additionally, miR-100-3p overexpression markedly elevated levels of *MAPK10, JUN*, *B2M*, *CANX*, *TAPBP*, *TNF-α*, *IL6*, *IL1A*, and *TLR3,* with nonsignificant upregulation of *NF*κ*B*, indicating activation of immune and inflammatory response signalling pathways (Figure 6J).

The regulatory role of the *BCAR4*-miRNA relationship was also validated by qRT-PCR in another placental cell line, BeWo (Figure S8). Significant knockdown of *BCAR4* led to a marked elevation in miR-100-3p expression and a reduction in *NUP43* expression, one of the targets of miR-100-3p (Figure S8A). There was also a decrease in the proliferative marker Ki67 following *BCAR4* depletion (Figure S8A). A similar trend was observed after miR-100-3p overexpression (Figure S8B). Interestingly, *BCAR4* overexpression reduced miR-100-3p levels and increased the expression of both *NUP43* and *Ki67* (Figure S8C). Therefore, these results align with our findings in JEG-3 cells and demonstrate a novel mechanistic role for *BCAR4* in modulating miR-100-3p expression to regulate trophoblast functions.

### *BCAR4* sponges miR-100-3p to regulate inflammatory cytokine release from JEG-3 cells

Multiple studies have consistently reported that preeclampsia is characterised by elevated levels of pro-inflammatory cytokines, such as tumour TNF-α, in maternal circulation, compared with healthy pregnancies (57). To investigate the functional impact of *BCAR4* and miR-100-3p on cytokine secretion, ELISA assay for TNF-α was performed. Knockdown of *BCAR4* and overexpression of miR-100-3p significantly increased TNF-α secretion from JEG-3 cells compared with their respective controls (Figure 6K). Conversely, overexpression of *BCAR4* reduced this secretion (Figure 6K). Importantly, co-transfection of pcDNA3.1-BCAR4 with the miR-100-3p mimic attenuated the induced increase in cytokine expression. Together, these findings identify *BCAR4* as a previously unrecognised regulator of trophoblast inflammation that suppresses inflammatory responses by sequestering miR-100-3p.

## Discussion

Although protein-coding genes have been extensively investigated, emerging evidence indicates that lncRNAs are critical regulators of placental biology and are frequently dysregulated in placental disorders, including PE (2,9–11). In this study, we uncovered the underlying mechanisms of *BCAR4* lncRNA, which was previously reported to be downregulated in PE placenta samples (12), to regulate trophoblast functions.

In loss-of-function experiments in JEG-3 cells using cellular assays revealed that silencing of *BCAR4* lncRNA reduces trophoblast cell proliferation and is accompanied by cell cycle arrest, increased apoptosis, elevated oxidative stress, and disruption of endothelial nitric oxide balance (Figure 1). Collectively, these findings indicate a collapse of cellular homeostasis, and these phenotypes recapitulate the features of PE, in which markedly increased trophoblast apoptosis and oxidative injury result in placental insufficiency (26,51). Depletion of *BCAR4* significantly impaired JEG-3 cell migration and increased levels of anti-angiogenic factors while reducing expression of pro-angiogenic factors (Figure 2). Consistently, tube formation in HUVEC cells was markedly reduced upon *BCAR4* depletion (Figure 2), indicating compromised spiral artery remodeling and angiogenic capacity. Consequently, shallow placentation due to insufficient trophoblast infiltration in the early stages of pregnancy, endothelial dysfunction and poor placental perfusion are caused by this shift toward an anti-angiogenic state, which is a key characteristic of PE pathophysiology (58–61). Conversely, *BCAR4* overexpression restores all *BCAR4*-mediated trophoblast defects, highlighting its critical role in sustaining trophoblast viability and function (Figure 1).

Unbiased transcriptomic profiling further reveals that *BCAR4* functions as a gatekeeper of inflammatory signalling as depletion of *BCAR4* triggers robust activation of a broad inflammatory program, including upregulation of cytokines such as TNF-α and IL6, activation of the NF-κB MAPK/JUN and TLR3 signaling pathways, and FLT1 anti-angiogenic marker expression (Figure 3), suggesting a coordinated shift towards a pro-inflammatory, pro-apoptotic state. Concurrently, NUP43, a nucleoporin whose role in placental biology remains completely unexplored, was significantly downregulated (Figure 3). Nucleoporins are known to regulate nucleocytoplasmic transport and gene transcription, thereby influencing cell proliferation, survival, and inflammatory signalling in different cancers (62–64). Upon depletion of *BCAR4*, reduced *IPO5* (Figure 3), which has been reported to interact with NUP43, may further compromise nucleocytoplasmic transport and inflammatory regulation (56). Consistently, after *BCAR4* knockdown, increased TNF-α secretion was confirmed by ELISA (Figure 6), which showed a connection with amplification of inflammatory cascades, which is characteristic of PE (65). Elevated TNF-α stimulates IL-6 production, inducing systemic inflammation, enhancing endothelial dysfunction associated with increased levels of sFLT-1, increasing oxidative stress, and disrupting trophoblast functions and placentation; hallmarks of PE (29,66–69). In contrast, overexpression of *BCAR4* reverses these effects, highlighting its key role as a negative regulator of inflammatory response.

Further, we demonstrate that *BCAR4* functions via a competing endogenous RNA (ceRNA) mechanism involving miR-100-3p in JEG-3 trophoblast cells. *BCAR4* directly associates with miR-100-3p, and microRNA sequencing revealed that it negatively regulates its abundance (Figure 4), consistent with a molecular sponge function. Notably, the role of miR-100-3p in trophoblast biology and PE have not been previously described. In our study, we observed that overexpression of miR-100-3p prevents trophoblast cell proliferation and induces apoptosis, closely phenocopying the effects of *BCAR4* depletion (Figure 5). Interestingly, we identified and validated *NUP43* as a direct target of miR-100-3p (Figure 6), indicating that miR-100-3p negatively regulate *NUP43* expression and may thereby influence cellular proliferation and inflammatory pathways, as previously reported in cancers (56). Our findings suggest that *BCAR4* sequesters miR-100-3p, thereby limiting its availability for *NUP43* repression and sustaining *NUP43* expression in trophoblasts.

Functional epistasis experiments established the regulatory hierarchy, as co-expression of *BCAR4* effectively rescued the anti-proliferative and pro-inflammatory effects induced by miR-100-3p overexpression and normalised TNF-α secretion (Figure 6J). We propose a model in which *BCAR4* lncRNA sustains trophoblast homeostasis by buffering miR-100-3p activity, thereby preserving *NUP43* expression (Figure 7). Disruption of this regulatory circuit amplifies inflammatory and stress pathways and collapses angiogenic and proliferation programmes, integrating both *BCAR4* lncRNA and miR-100-3p dysregulation into the complex pathology of PE as promising therapeutic candidates. However, the direct association of NUP43 with the regulation of trophoblast functions needs to be assessed in future studies.

**Figure 7:**
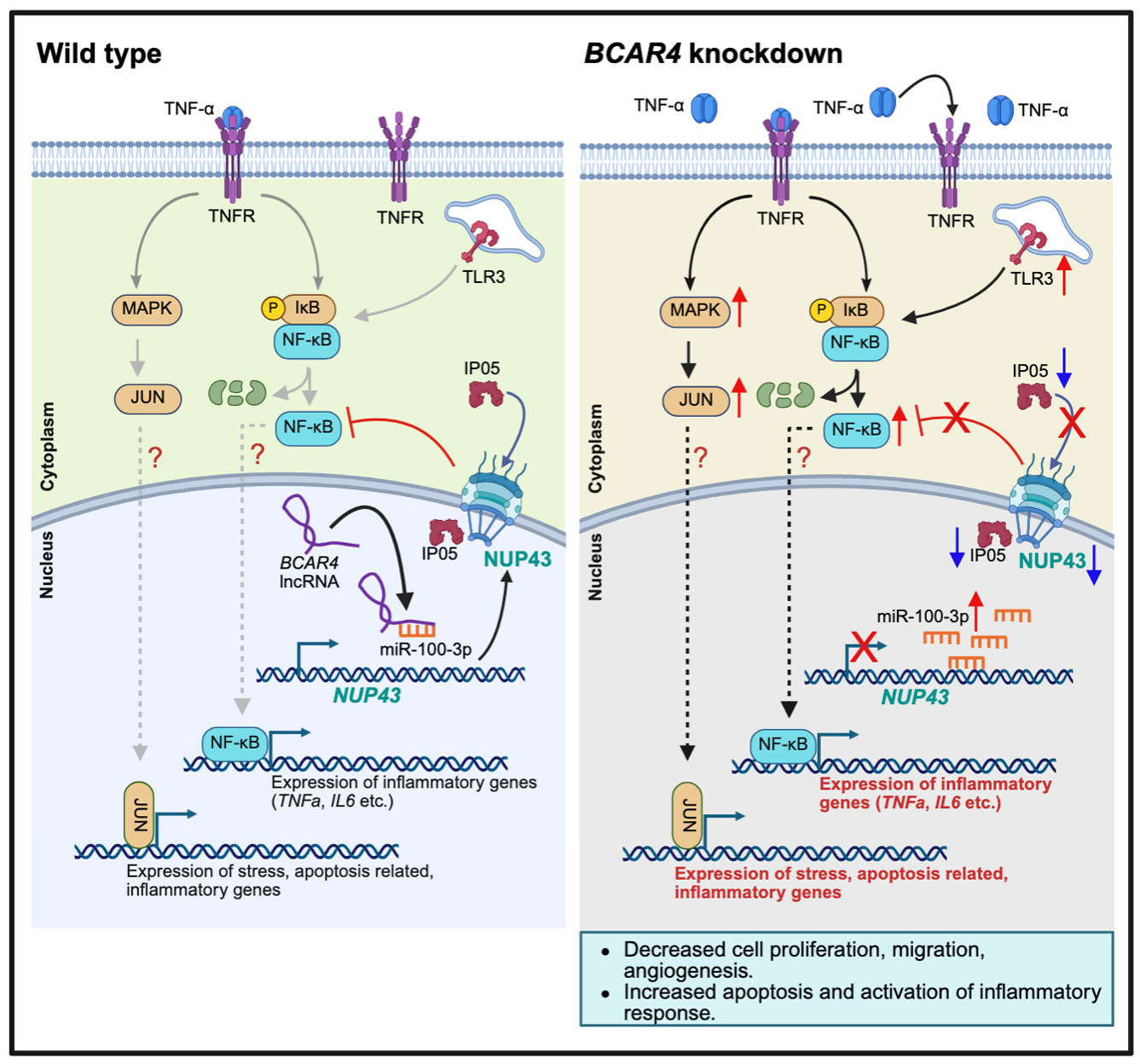
Schematic representation of the molecular pathway illustrating the *BCAR4*-dependent miR-100-3p regulation in JEG-3 trophoblast cells. The diagram provides mechanistic insight into how lncRNA *BCAR4* regulates miR-100-3p, contributing to disease pathogenesis. The schematic was created using BioRender (https://BioRender.com).

In summary, we demonstrate that *BCAR4* lncRNA is a central node in trophoblast homeostasis and delineates a previously uncharacterized *BCAR4* lncRNA-regulated miR-100-3p pathway. This molecular mechanism coordinates trophoblast cell growth, angiogenic activity, and inflammatory signalling, and its dysregulation contributes to key pathological features of PE. This study identifies the pathway as a promising target for the development of innovative therapeutic strategies.

## Materials and Methods

### Cell culture

The trophoblast cell line JEG-3, BeWo and primary Human Umbilical Vein Endothelial Cells (HUVEC) cells were brought from American Type Culture Collection (ATCC, USA). JEG-3 cells were maintained in Endothelial Cell Expansion Medium (EMEM, HIMEDIA, India) containing 10% fetal bovine serum (FBS, Gibco, USA) and 1% Penicillin-streptomycin (pen-strep, Gibco, USA), and BeWo cells were cultured in Nutrient Mixture F-12 Ham, Kaighn’s Modification (F-12 Ham, HIMEDIA, India) containing 10% fetal bovine serum (FBS, Gibco, USA) and 1% Penicillin-streptomycin (pen-strep, Gibco, USA), respectively. HUVEC cells were grown in HiEndoXL^TM^ Endothelial Cell Expansion Medium, Reduced serum (HIMEDIA, India), supplemented with 10% FBS and 1% pen-strep. All cells were routinely maintained at 37 °C in a humidified incubator containing 5% CO_2_, and fresh culture medium was replaced at 2-day intervals, depending on cell confluency and condition.

### Transfection

Transfection of JEG-3 cells (60%–70% confluence) and BeWo cells (50-60% confluence) with commercially available either 50 nM of Lincode SMARTpool siRNA targeting *BCAR4* lncRNA (R-030589-00-0005, Horizon, USA) and Lincode Non-targeting Pool as control siRNA (D-001320-10-05, Horizon, USA) was performed using DharmaFECT3 (Horizon, USA) in Opti-MEM (Gibco, USA) and incubated for 24 h in the incubator at 37 °C with 5% CO_2_ according to the manufacturer’s protocol. For *BCAR4* overexpression 2.5 µg of plasmid with N-terminal EGFP tag but untranslatable version of *BCAR4* transcript 1 pcDNA3.1-*BCAR4* (Synthesized by GenScript, USA) and control plasmid pcDNA3.1 (GenScript, USA) were transfected to the JEG-3 (70%–80% confluence) and BeWo cells (50-60% confluence) cells using Lipofectamin 2000 (Thermo Fisher, USA) and incubated for 24 h in Opti-MEM following the manufacturer’s instructions. 20 nM of miRIDIAN microRNA Human hsa-miR-100-3p-Mimic (C-301032-01-0005, Horizon, USA) was transfected in JEG-3 (60%–70% confluence) and BeWo cells (50-60% confluence) cells for the overexpression of miR-100-3p with miRIDIAN microRNA Mimic Negative Control (CN-001000-01-05, Horizon, USA) using Lipofectamine RNAiMax (Thermo Fisher, USA) and incubated for 24 h. For co-transfection, either of both 2.5 µg of plasmids pcDNA3.1-BCAR4 and 20 nM of miRIDIAN microRNA Human has-miR-100-3p-Mimic or both pcDNA3.1 and miRIDIAN microRNA Mimic Negative Control were transfected using Lipofectamine 2000 and incubated for 24 h in Opti-MEM. The cells were harvested 24 h post-transfection for subsequent experiments.

### MTT assay

Cell cytotoxicity was estimated using the MTT assay kit (Invitrogen, USA). 5 × 10^4^ JEG-3 cells were seeded into each well of a flat-bottom 96-well plate. After 12 h, cells were transfected with either *BCAR4* siRNA, pcDNA3.1-BCAR4, or miR-100-3p mimic, along with their respective controls. Viability was measured at different time points by staining with 3-(4,5-dimethylthiazol-2-yl)-2,5-diphenyltetrazolium bromide dye. Absorbance was measured at 450 nm using an xMark^TM^ Microplate Spectrophotometer (Bio-Rad, USA).

### RNA isolation and qRT-PCR

Total RNA was extracted from trophoblast cells using the RNeasy Plus Mini Kit (QIAGEN, Germany) following the manufacturer’s protocol. Then cDNA (First-strand) synthesis from isolated total RNA was performed by using the iScript cDNA Synthesis Kit for qRT-PCR (Bio-Rad, India) and analysed by qRT-PCR using the iTaq Universal SYBR Green Mix 2500R (Bio-Rad, India). The 2^^-ΔΔCT^ method was used to calculate the fold changes of target gene expression relative to internal control. *HPRT1* gene (*hypoxanthine phosphoribosyltransferase 1*) and U6 (*U6 small nuclear RNA*) were used as internal controls for lncRNA/mRNA and miRNA, respectively. Primer sequences are listed in Table S3.

### Subcellular Fractionation

The PARIS Kit (Invitrogen, USA) was used to extract cytosolic and nuclear fractions and isolate RNA from both fractions of JEG-3 cells according to the manufacturer’s protocol to test *BCAR4* expression in subcellular fraction. The levels of *BCAR4*, TUBA1A (Tubulin alpha-1A), and H3 (Histone 3) were tested by qRT-PCR. TUBA1A (Tubulin alpha-1A) and H3 were used as a cytoplasmic control and a nuclear control, respectively. Expression of genes was calculated using 2^^-ΔCT^, followed by calculation of the percentage of fractions for each gene.

As we were unable to detect miR-100-3p expression using the PARIS Kit, we employed an alternative method for cellular fractionation. After trypsinization, JEG-3 cells were pelleted and washed with cold PBS. Cells were lysed using lysis buffer (10mM Tris-HCl (pH-7.4), 10mM NaCl, 3mM MgCl2, 0.1% NP40 in DEPC water), supplemented with RNasin Plus RNase inhibitor (Promega, USA) and incubated at 4 °C for 15 min. Then, the cytoplasmic fraction as supernatant was collected by centrifugation at 2000 rpm for 2 min at 4 °C. Next, RLT buffer from the RNA isolation kit was added to the nuclear pellet and cytoplasmic fraction, and RNA was isolated using the RNeasy Plus Mini Kit (QIAGEN, Germany) following the manufacturer’s instructions. Expression of miR-100-3p was calculated using 2^^-ΔCT^. TUBB3 (Tubulin beta) and U6 were used as a cytoplasmic control and a nuclear control, respectively. The primer list is shown in Table S3.

### Western blotting

Protein was extracted by RIPA lysis buffer (Merck, USA) supplemented with Halt protease inhibitor cocktail (Thermo Fisher, USA). Concentration of protein was measured using CB™ Protein Assay (G Biosciences, USA). Equal amounts of protein (50 µg) from each sample were denatured, loaded onto a polyacrylamide gel, separated by SDS-PAGE, and subjected to electrophoresis for 1.5 h at 80 V. The gel was then transferred to Nitrocellulose membranes 0.2 µM (Bio-Rad, USA). The membrane was blocked with 5% non-fat dry milk for 1 hour, and then incubated with primary antibodies overnight at 4 °C. The next day, after three times washing of the membrane with Phosphate-buffered saline with 0.1% (vol/vol) Tween-20 (PBST), incubated with HRP-conjugated secondary antibodies for 1 hour at room temperature (RT). Then the membrane was washed three times with PBST. The blot was developed using chemiluminescence with the Chemidoc MP imaging system (Bio-Rad, USA). The list of antibodies is shown in Table S4.

### EdU Proliferation Assay

The trophoblast cell JEG-3 proliferation was assessed by EdU incorporation using Click Chemistry Click-iT™ EdU Cell Proliferation Kit for Imaging, Alexa Fluor™ 488 dye (Invitrogen, India). 6 × 10^4^ JEG-3 cells were seeded on the 0.01% poly-L-Lysine (MERCK, India) coated cover slip placed in each well of a 24-well plate. After 12 h, cells were transfected in Opti-MEM and incubated for 24 h in the incubator. Cells were incubated with 10 μM EdU for 2 h in Opti-MEM, then washed with PBS. Then cells were fixed with 3.7% paraformaldehyde for 15 min at RT, followed by washing twice with 3% BSA in PBS. After permeabilization of cells with PBS containing 0.5% Triton X-100 for 20 min, cells were incubated in Click-iT buffer for 30 min at RT, then washed 3 times with 1% BSA in PBS. Cells were stained with Hoechst, washed with 1% BSA in PBS, and dried at RT. Then cells were mounted with ProLong™ Diamond Antifade Mountant media (Invitrogen, India). Images were captured under a fluorescence microscope (Olympus IX83) with a 40X objective. EdU-positive cells were counted manually from at least five individual fields per biological replicate. Three independent biological replicates were used.

### Flow cytometry analysis for cell apoptosis and cell cycle

2.5 × 10^5^ of JEG-3 cells were seeded into each well of a 6-well plate and transfected cells with either control siRNA or *BCAR4* siRNA and incubated for 24 h in incubator at 37 °C, 5% CO_2_. For apoptosis analysis, the cells were initially stained with 5 μL 7-AAD (BD Biosciences, USA) for 10 min at RT, followed by 2.5 μL Annexin V-FITC (BD Biosciences, USA) for 30 min at 4 °C in the dark. This procedure enabled identification of the viable cells (Annexin V^−^/7-AAD^−^), early apoptotic (Annexin V^+^/7-AAD^−^), late apoptotic (Annexin V^+^/7-AAD^+^), and necrotic (Annexin V^−^/7-AAD^+^) cells by means of four-quadrant gating on the BD FACs Canto II analyser (BD Biosciences, USA). In the cell cycle analysis, first the treated cells were fixed in 4% paraformaldehyde for 15 min at RT and subsequently permeabilised with 0.1% Triton X-100. Then the cell suspension was stained with 5μl 7-AAD for 10 min at RT, followed by FACS acquisition. The cells were gated for singlet events via FSC-H vs FSC-A, and singlet events were analysed for G_0_/G_1_ (2N DNA), S phase (2N-4N), and G_2_/M (4N) distributions using FlowJo software v10. Unstained controls were included for gating and quality control purposes, and data were expressed as mean ± SD from n≥3 independent biological replicates. *P* values were calculated using a (two-tailed) unpaired t-test in GraphPad Prism 10.

### ROS Measurement by Flow Cytometry

Intracellular ROS levels were determined using 2′,7′-dichlorofluorescin diacetate (DCFH-DA, MERCK, USA). Transfected JEG-3 cells, either with control siRNA or *BCAR4* siRNA for 24 h, were harvested. Cells were treated with 500 nM H_2_O_2_ in the media for 1 h as a positive control. Cells were incubated with 20 µM DCFH-DA in culture medium at 37 °C for 30 min in the dark, washed with PBS. Then fluorescence intensity of oxidised DCF was analysed by flow cytometry (BD FACSVerse) (excitation: 488 nm; emission: 525–530 nm). The percentage of ROS-positive cells from captured events was used to quantify ROS levels from three independent biological replicates using FlowJo software v10.

### Wound Healing Assay

6 × 10^4^ JEG-3 cells were seeded into each well of a 24-well plate, and after 12 h, the cells were transfected. 24 h after transfection, the monolayer cells were scratched with a 10 µL plastic tip in a straight line and subsequently washed with PBS to remove cell debris. The scratched cells were then cultured in medium supplemented with 1% FBS and returned to the incubator. Images were captured using a phase-contrast microscope (10X objective) (Olympus IX83 fluorescence microscope) at 0 h and 24 h after scratch. Cell migration into the wound was quantified as an area using ImageJ.

### Transwell migration assay

After 24 h of transfection, 5 × 10^4^ JEG-3 cells were harvested and resuspended in 200 μL medium containing 1% FBS and plated in the upper chamber with the non-coated membrane (24-well insert; pore size, 8 μm; BRAND, Germany). Where 300 μL MEM medium with 10 % FBS in the lower chamber was used as a chemoattractant. The chambers were incubated at 37 °C and 5% CO_2_ for 24 h. The migrated cells on the membrane of the lower chamber were washed 2 times with 1X PBS and fixed with 10% formalin for 20 min at RT. Then, the cells were stained with 0.1% Crystal Violet for 15 min, followed by 2 washes with water. After drying the membrane, images of migrated cells were captured using an inverted phase-contrast microscope (Olympus IX83 fluorescence microscope) with a 10X objective. Further, for colorimetric analysis, cells on the membrane were lysed with 200 μL of 10 % acetic acid, and the released Crystal Violet stain was measured. Then, 100 μL of each sample was loaded into a 96-well clear-bottom plate with two technical replicates, and the migrated cells were quantified by measuring the optical density of 10% acetic acid at 595 nm using the xMARK^TM^ Microplate spectrophotometer (Bio-Rad, USA).

### Luciferase Reporter Assay

Interactions of miR-100-3p with *NUP43* were determined with TargetScan (https://www.targetscan.org/vert_80/). Wild-type (wt) sequence of *NUP43* containing the miR-100-3p binding site was cloned into the pMIR-REPORT Luciferase vector using SpeI (NEB, USA) and SacI (NEB, USA) restriction sites to generate the Luciferase construct. A mutant sequence (mut) was generated by overlapping PCR using primers containing the mutant sequence, followed by cloning into the pMIR-REPORT Luciferase vector. All primers listed in Table S3. 6 × 10^4^ JEG-3 cells were cultured in 24-well culture plates for 12 h and then co-transfected with 250 ng of WT/mut luciferase constructs and either 20 nM of control or miR-100-3p mimic along with 10 ng Renilla luciferase reporter plasmid (pRL-TK) by Lipofectamine 2000 and incubated in incubator (37 °C/5% CO_2_). After 24 h of transfection, cells were lysed with 100 μl of Reporter Lysis Buffer, and luciferase activity was measured using the Dual-Luciferase Reporter Assay System (Promega, USA) according to the manufacturer’s protocol. Relative luciferase activity was calculated using Renilla luciferase activity, which served as an internal control.

### RNA-Pull down assay

2.5 × 10^5^ JEG-3 trophoblast cells were seeded in each well of a six-well plate. 12 h of post-seeding, transfection was performed with 20 nM of 5’-biotin-labelled either scramble control or miR-100-3p mimic (Synthesized by GenScript, USA) using Lipofectamine RNAimax (Thermo Fisher, USA) with 4 sets of technical replicates for each biological replicate and incubated for 24 h in the incubator. Assay was carried out in three independent biological replicates. Following removal of culture medium, cells were washed twice with ice-cold 1× PBS, harvested by scraping, and pooled together all four technical replicates from either scramble control or miR-100-3p transfected cells in a single eppendorf tube. The collected cells were subsequently pelleted by centrifugation at 2,000 × g for 5 min at 4 °C, and were resuspended in 550 μL lysis buffer (20 mM Tris-HCl pH 7.5, 100 mM KCl, 5 mM MgCl_2_, 0.3% NP-40) supplemented with Protease inhibitor (cOmplete Mini, EDTA-free, Roche, Germany) and RNasin Plus RNase inhibitor (Promega, USA) and gently mixed by pipetting followed by incubation on ice for 10 min. Lysates were then centrifuged at 18,000 × g for 10 min at 4 °C, and the supernatant was transferred to a fresh microcentrifuge tube. Then 100 μL of Streptavidin

Dynabeads M280 (Thermo Fisher, USA) was incubated with 500 μL lysate at 4 °C overnight on a rotator, and 50 μL of lysate was kept aside as the input sample. The following day, bead-bound RNA complexes were collected by centrifugation at 2,000 × g for 2 min and washed four times with 500 μL lysis buffer. Bound RNAs were subsequently isolated using TRIzol reagent (Invitrogen, USA). Briefly, 250 μL nuclease-free water and 750 μL TRIzol were added to each sample, followed by thorough mixing. Then 200 μL chloroform was added, followed by vigorous vortexing for 45 s and incubation for 2–3 min at RT. Samples were centrifuged at 18,000 × g for 15 min at 4 °C, and the aqueous phase (∼500–600 μL) was carefully transferred to a fresh tube. An equal volume of isopropanol and 5 μL GlycoBlue Coprecipitant (Invitrogen, USA) were added, mixed thoroughly, and incubated at RT for 10 min. RNA was subsequently precipitated by centrifugation at 18,000 × g for 15 min at 4 °C, washed twice with 1 mL pre-chilled 70% ethanol, air-dried, and finally resuspended in 20 μL nuclease-free water. Similarly, total RNA was isolated from each input sample. Gene enrichment was assessed by qRT–qPCR with primer sequences provided in Table S3.

### TNF-α ELISA

24 h after transfection, supernatants from cultured cells were collected to determine the level of autocrine TNF-α using the Human TNF-α ELISA kit (G Biosciences, USA) according to the manufacturer’s guidelines. 100 μL of each supernatant was used, and each in two technical replicates. The assay sensitivity was 6.4 pg/mL. The absorbance was detected at 450 nm. Samples from three biological replicates were tested.

### Total RNA-Sequencing Library Preparation

Total RNA was isolated from the JEG-3 cells treated with either control siRNA or *BCAR4* siRNA using the RNeasy Plus Mini Kit (QIAGEN, Germany). Total RNA (25 ng–1 μg) from each sample was used for library preparation. Ribosomal RNA depletion was performed using the QIAseq FastSelect-rRNA HMR Kit (QIAGEN, Germany) in combination with the KAPA RNA HyperPrep Kit (Roche, Germany), according to the manufacturer’s protocols. Briefly, RNA fragmentation and priming were carried out using KAPA fragmentation and priming mix with FastSelect reagent, followed by thermal cycling based on RNA integrity. First-strand cDNA was synthesized using the provided master mix, followed by second-strand synthesis and A-tailing. Subsequently, diluted KAPA adapters were ligated to the libraries, and adapter-ligated products were purified using KAPA Pure beads. Sequential bead-based cleanups were performed using 0.63X and 0.7X bead-to-sample ratios with PEG/NaCl solution. After PCR (8–14 cycles) amplification, the libraries underwent to a final 1.0X bead-based cleanup. A Qubit 3.0 Fluorometer (Thermo Fisher, India) was used to measure library concentration, and an Agilent 2100 Bioanalyzer was used to evaluate size distribution. Using 150 bp paired-end reads, the generated libraries were sequenced on an Illumina NovaSeq 6000 platform at the facility of Nucleome Informatics Pvt Ltd, Hyderabad, India.

### Total RNA-seq data analysis

RNA-seq fastq files were subjected to quality control (QC) and adapter trimming utilizing FastQC (v0.12.1) and Fastp (v0.23.4) to exclude low-quality reads and adapter sequences. High-quality reads were then aligned to the human reference genome (GRCh38/hg38) using HISAT2 (v2.2.1), ensuring accurate mapping for both mRNA and lncRNA transcripts. Gene-level quantification was conducted with SALMON (v1.10.3), subsequently followed by differential gene expression (DGE) analysis of mRNA with DESeq2 (v1.44.0). Genes with an adjusted *P* value (Padj) < 0.05 were considered differentially expressed. The count table was obtained using featureCounts. Heatmaps were generated utilizing the R package pheatmap (v1.0.12), and Volcano plots were made using ggplot2 (v3.5.1) in R. Deeptools (v3.5.6) was used to generate bigwig files from bam files, and Bigwig tracks were visualised using UCSC Genome Browser Track Hubs. Gene Ontology (GO) enrichment analysis was performed using the ShinyGO (0.85.1) platform.

### Small RNA-Sequencing Library Preparation

After 24 h of transfection with either control siRNA or *BCAR4* siRNA in JEG-3 cells, around 3X 10^5^ cells were harvested for RNA isolation using miRNeasy Micro Kit (Qiagen # 217084) according to the manufacturer’s protocol. For RNA extraction, 700 µl of TRIzol lysis reagent was added to the cell pellet and incubated for 5 min. Subsequently, 140 µl of chloroform was added, followed by incubation for 2–3 min. The lysates were centrifuged at 12,000 × g for 15 min at 4°C, and the upper aqueous phase was carefully transferred to a fresh tube. 1.5 volumes of 100% ethanol were mixed with the samples and then 700 μl of the sample was loaded onto the RNeasy minElute Spin Column. The column was centrifuged at 8,000 x g for 15 secs and sequentially washed with 700 μl of Buffer RWT, 500 μl of Buffer RPE, and 500 μl of 80% ethanol. The membrane was air-dried by centrifugation at full speed for 5 min, and RNA was finally eluted in 25 µl RNase-free water.

Small RNA libraries were generated using the QIAseq miRNA Library Kit (Qiagen, Germany) with ∼100 ng total RNA, according to the manufacturer’s guidelines. Libraries were sequenced using 50 bp single-end reads on an NovaSeq 6000 platform (Illumina, USA) with SP flow cell at the Nucleome Informatics Pvt Ltd, Hyderabad, India.

### Small RNA-seq data analysis

Raw reads were assessed for base quality and adapter content using FastQC (v0.12.1). Adapter trimming and removal of low-quality bases were performed with Fastp (v0.24.0). Human hairpin and mature miRNAs were obtained from miRbase (https://www.mirbase.org/). Cleaned reads were subsequently used for miRNA identification and quantification using the miRDeep2 pipeline (v0.1.3). Differentially expressed miRNAs were analysed using DESeq2 (v1.44.0).

Target prediction for lncRNA–miRNA interactions was performed for all differentially expressed miRNAs using RNAHybrid (http://bibiserv.cebitec.uni-bielefeld.de/rnahybrid) and miRanda (http://www.microrna.org/). Predicted mRNA targets of miR-100-3p were identified using the TargetScan bioinformatics platform (https://www.targetscan.org/vert_80/). ggplot2 package (v3.5.1) in R was used to generate Volcano plots for differentially expressed miRNAs.

### Quantification and statistical analysis

The sample size was not predetermined using any statistical technique, and all quantifications were carried out without blinding. The figure legends included statistical characteristics such as the precise value of “n,” “significance of P values,” and the kinds of statistical tests for all qRT-PCR, cellular assays, and western blotting. For statistical analysis, the two-tailed unpaired t-test was used. As stated in the figure legends, error bars on bar graphs depict the mean ± SD and are derived from at least three biological replicates. Prism 10 (GraphPad) was used for statistical analysis. The “Methods” section provides a detailed explanation of all statistical tests utilised for sequencing data analysis.

## Data availability

All raw data FASTQ files, and processed files generated from total RNA-sequencing and miRNA-sequencing analysis in this study are deposited in NCBI Gene Expression Omnibus (GEO) under accession numbers GSE334641 (Go to https://www.ncbi.nlm.nih.gov/geo/query/acc.cgi?acc=GSE334641) with reviewer token “crafkaqwbxkftgh”, and GSE334640 (Go to https://www.ncbi.nlm.nih.gov/geo/query/acc.cgi?acc=GSE334640) with reviewer token “apczmaiwzvilpab”, respectively. The data supporting the findings of this study are available from the corresponding author upon reasonable request.

## Author contributions

Conceptualization and design: I.B. P.K; Development of methodology: I.B.; Acquisition of data: I.B., S.R.; FACS analysis H.D.; Analysis and interpretation of data: I.B., P.K., S.R.; Writing of the manuscript: I.B.; Critical review of the manuscript: P.K.; Data curation: I.B.; Supervision: I.B., P.K. Funding acquisition: I.B.

## Acknowledgments

We thank M. Rana. S. Sundaram and S. Pandey for helping with the experiment. We thank A. Tanwar for helping with the GEO submission. We thank R. Kulshreshtha for gifting pMIR-REPORT and pRL-Null vectors. We also thank A. Thakur for critical reading of our manuscript. This work was funded by Ramalingaswami Re-entry Fellowship, Department of Biotechnology, Govt. of India (BT/RLF/Re-entry/22/2021 to I.B.). The funders had no role in study design, data collection and analysis, decision to publish, or preparation of the manuscript.

## References

1. Djebali, S., Davis, C.A., Merkel, A., Dobin, A., Lassmann, T., Mortazavi, A., Tanzer, A., Lagarde, J., Lin, W., Schlesinger, F. et al. (2012) Landscape of transcription in human cells. Nature, 489, 101–108.

2. Ferrer, J. and Dimitrova, N. (2024) Transcription regulation by long non-coding RNAs: mechanisms and disease relevance. Nat Rev Mol Cell Biol, 25, 396–415.

3. Sun, Q., Hao, Q. and Prasanth, K.V. (2018) Nuclear Long Noncoding RNAs: Key Regulators of Gene Expression. Trends Genet, 34, 142–157.

4. Zhou, J., Xu, J., Zhang, L., Liu, S., Ma, Y., Wen, X., Hao, J., Li, Z., Ni, Y., Li, X. et al. (2019) Combined Single-Cell Profiling of lncRNAs and Functional Screening Reveals that H19 Is Pivotal for Embryonic Hematopoietic Stem Cell Development. Cell Stem Cell, 24, 285–298.e285.

5. Wang, N., He, J., Feng, X., Liao, S., Zhao, Y., Tang, F. and Kee, K. (2023) Single-cell profiling of lncRNAs in human germ cells and molecular analysis reveals transcriptional regulation of LNC1845 on LHX8. Elife, 12, e78421.

6. Gude, N.M., Roberts, C.T., Kalionis, B. and King, R.G. (2004) Growth and function of the normal human placenta. Thromb Res, 114, 397–407.

7. Zhang, W., Le, C., Yi, S., Liu, W., Liu, X., Yin, Z., Wang, H., Gao, R., Gao, S. and Chen, J. (2026) Single-cell analysis reveals essential lncRNAs regulating human trophoblast lineage differentiation. Life Medicine, 5.

8. Marchese, F.P., Raimondi, I. and Huarte, M. (2017) The multidimensional mechanisms of long noncoding RNA function. Genome Biol, 18, 206.

9. Bhan, A., Soleimani, M. and Mandal, S.S. (2017) Long Noncoding RNA and Cancer: A New Paradigm. Cancer Res, 77, 3965–3981.

10. Wang, X., Chen, Y., Du, L., Li, X., Li, X. and Chen, D. (2018) Evaluation of circulating placenta-related long noncoding RNAs as potential biomarkers for preeclampsia. Exp Ther Med, 15, 4309–4317.

11. Monteiro, L.J., Peñailillo, R., Sánchez, M., Acuña-Gallardo, S., Mönckeberg, M., Ong, J., Choolani, M., Illanes, S.E. and Nardocci, G. (2021) The Role of Long Non-Coding RNAs in Trophoblast Regulation in Preeclampsia and Intrauterine Growth Restriction. Genes (Basel), 12.

12. Gong, S., Gaccioli, F., Dopierala, J., Sovio, U., Cook, E., Volders, P.J., Martens, L., Kirk, P.D.W., Richardson, S., Smith, G.C.S. et al. (2021) The RNA landscape of the human placenta in health and disease. Nat Commun, 12, 2639.

13. Moran, Y., Agron, M., Praher, D. and Technau, U. (2017) The evolutionary origin of plant and animal microRNAs. Nat Ecol Evol, 1, 27.

14. Meng, L., Teerds, K., Tang, Z., Zuo, B. and Hong, L. (2021) Editorial: Non-coding RNAs in Reproductive Biology. Front Cell Dev Biol, 9, 712467.

15. Lv, Y., Lu, C., Ji, X., Miao, Z., Long, W., Ding, H. and Lv, M. (2019) Roles of microRNAs in preeclampsia. J Cell Physiol, 234, 1052–1061.

16. Lykoudi, A., Kolialexi, A., Lambrou, G.I., Braoudaki, M., Siristatidis, C., Papaioanou, G.K., Tzetis, M., Mavrou, A. and Papantoniou, N. (2018) Dysregulated placental microRNAs in Early and Late onset Preeclampsia. Placenta, 61, 24–32.

17. Bounds, K.R., Chiasson, V.L., Pan, L.J., Gupta, S. and Chatterjee, P. (2017) MicroRNAs: New Players in the Pathobiology of Preeclampsia. Front Cardiovasc Med, 4, 60.

18. Ma, B., Wang, S., Wu, W., Shan, P., Chen, Y., Meng, J., Xing, L., Yun, J., Hao, L., Wang, X. et al. (2023) Mechanisms of circRNA/lncRNA-miRNA interactions and applications in disease and drug research. Biomed Pharmacother, 162, 114672.

19. Murphy, V.E., Smith, R., Giles, W.B. and Clifton, V.L. (2006) Endocrine regulation of human fetal growth: the role of the mother, placenta, and fetus. Endocr Rev, 27, 141–169.

20. Burton, G.J. and Fowden, A.L. (2015) The placenta: a multifaceted, transient organ. Philos Trans R Soc Lond B Biol Sci, 370, 20140066.

21. PrabhuDas, M., Bonney, E., Caron, K., Dey, S., Erlebacher, A., Fazleabas, A., Fisher, S., Golos, T., Matzuk, M., McCune, J.M. et al. (2015) Immune mechanisms at the maternal-fetal interface: perspectives and challenges. Nat Immunol, 16, 328–334.

22. Aplin, J.D., Myers, J.E., Timms, K. and Westwood, M. (2020) Tracking placental development in health and disease. Nat Rev Endocrinol, 16, 479–494.

23. Burton, G.J., Fowden, A.L. and Thornburg, K.L. (2016) Placental Origins of Chronic Disease. Physiol Rev, 96, 1509–1565.

24. Roberts, J.M. (2024) Preeclampsia epidemiology(ies) and pathophysiology(ies). Best Pract Res Clin Obstet Gynaecol, 94, 102480.

25. Mol, B.W.J., Roberts, C.T., Thangaratinam, S., Magee, L.A., de Groot, C.J.M. and Hofmeyr, G.J. (2016) Pre-eclampsia. Lancet, 387, 999–1011.

26. Burton, G.J., Redman, C.W., Roberts, J.M. and Moffett, A. (2019) Pre-eclampsia: pathophysiology and clinical implications. BMJ, 366, l2381.

27. Sircar, M., Thadhani, R. and Karumanchi, S.A. (2015) Pathogenesis of preeclampsia. Curr Opin Nephrol Hypertens, 24, 131–138.

28. Chang, K.J., Seow, K.M. and Chen, K.H. (2023) Preeclampsia: Recent Advances in Predicting, Preventing, and Managing the Maternal and Fetal Life-Threatening Condition. Int J Environ Res Public Health, 20.

29. Torres-Torres, J., Espino, Y.S.S., Martinez-Portilla, R., Borboa-Olivares, H., Estrada-Gutierrez, G., Acevedo-Gallegos, S., Ruiz-Ramirez, E., Velasco-Espin, M., Cerda-Flores, P., Ramirez-Gonzalez, A. et al. (2024) A Narrative Review on the Pathophysiology of Preeclampsia. Int J Mol Sci, 25.

30. Zhang, X., Chen, Y., Wang, X., Zhang, Z., Wang, J., Shen, Y., Hu, Y. and Wu, X. (2022) NINJ1 triggers extravillous trophoblast cell dysfunction through blocking the STAT3 signaling pathway. Genes Genomics, 44, 1385–1397.

31. Wu, H.Y., Wang, X.H., Liu, K. and Zhang, J.L. (2020) LncRNA MALAT1 regulates trophoblast cells migration and invasion via miR-206/IGF-1 axis. Cell Cycle, 19, 39–52.

32. Li, J.L., Li, R., Gao, Y., Guo, W.C., Shi, P.X. and Li, M. (2018) LncRNA CCAT1 promotes the progression of preeclampsia by regulating CDK4. Eur Rev Med Pharmacol Sci, 22, 1216–1223.

33. Zhang, Y., Zou, Y., Wang, W., Zuo, Q., Jiang, Z., Sun, M., De, W. and Sun, L. (2015) Down-regulated long non-coding RNA MEG3 and its effect on promoting apoptosis and suppressing migration of trophoblast cells. J Cell Biochem, 116, 542–550.

34. Chen, Q., Jiang, S., Liu, H., Gao, Y., Yang, X., Ren, Z., Gao, Y., Xiao, L., Hu, H., Yu, Y. et al. (2020) Association of lncRNA SH3PXD2A-AS1 with preeclampsia and its function in invasion and migration of placental trophoblast cells. Cell Death Dis, 11, 583.

35. Jiang, S., Chen, Q., Liu, H., Gao, Y., Yang, X., Ren, Z., Gao, Y., Xiao, L., Zhong, M., Yu, Y. et al. (2020) Preeclampsia-Associated lncRNA INHBA-AS1 Regulates the Proliferation, Invasion, and Migration of Placental Trophoblast Cells. Mol Ther Nucleic Acids, 22, 684–695.

36. Qiu, Q. and Tan, J. (2022) Long noncoding RNA WT1-AS regulates trophoblast proliferation, migration, and invasion via the microRNA-186-5p/CADM2 axis. Open Med (Wars), 17, 1903–1914.

37. Chen, X., Kong, X., Niu, G., Qin, F., Duan, Y. and Ren, F. (2022) Long non-coding RNA PAXIP-AS1 promotes viability, invasion, and migration of HTR-8/SVneo cells through miR-210-3p/BDNF axis. Hypertens Pregnancy, 41, 107–115.

38. Wang, Y., Gao, Y., Liu, L., Ma, K., He, Y., Qi, H. and Zhang, X. (2026) LncRNA UNC5C-AS1 inhibits angiogenesis and induces endothelial apoptosis via the miR-148a-3p/EMP1 axis in preeclampsia. Cell Adh Migr, 20, 2622820.

39. Meijer, D., van Agthoven, T., Bosma, P.T., Nooter, K. and Dorssers, L.C. (2006) Functional screen for genes responsible for tamoxifen resistance in human breast cancer cells. Mol Cancer Res, 4, 379–386.

40. Wang, X., He, H., Rui, W., Xie, X., Wang, D. and Zhu, Y. (2020) Long Non-Coding RNA BCAR4 Binds to miR-644a and Targets TLX1 to Promote the Progression of Bladder Cancer. Onco Targets Ther, 13, 2483–2490.

41. Ouyang, S., Zhou, X., Chen, Z., Wang, M., Zheng, X. and Xie, M. (2019) LncRNA BCAR4, targeting to miR-665/STAT3 signaling, maintains cancer stem cells stemness and promotes tumorigenicity in colorectal cancer. Cancer Cell Int, 19, 72.

42. Yang, H., Yan, L., Sun, K., Sun, X., Zhang, X., Cai, K. and Song, T. (2019) lncRNA BCAR4 Increases Viability, Invasion, and Migration of Non-Small Cell Lung Cancer Cells by Targeting Glioma-Associated Oncogene 2 (GLI2). Oncol Res, 27, 359–369.

43. Xing, Z., Lin, A., Li, C., Liang, K., Wang, S., Liu, Y., Park, P.K., Qin, L., Wei, Y., Hawke, D.H. et al. (2014) lncRNA directs cooperative epigenetic regulation downstream of chemokine signals. Cell, 159, 1110–1125.

44. Ju, L., Zhou, Y.M. and Yang, G.S. (2016) Up-regulation of long non-coding RNA BCAR4 predicts a poor prognosis in patients with osteosarcoma, and promotes cell invasion and metastasis. Eur Rev Med Pharmacol Sci, 20, 4445–4451.

45. Gan, F.J., Li, Y., Xu, M.X., Zhou, T., Wu, S., Hu, K., Li, Y., Sun, S.H. and Luo, Q. (2021) LncRNA BCAR4 expression predicts the clinical response to neoadjuvant chemotherapy in patients with locally advanced breast cancer. Cancer Biomark, 32, 339–351.

46. Zhao, W., Wang, Z., Fang, X., Li, N. and Fang, J. (2019) Long noncoding RNA Breast cancer antiestrogen resistance 4 is associated with cancer progression and its significant prognostic value. J Cell Physiol, 234, 12956–12963.

47. Bulmer, J.N., Morrison, L. and Johnson, P.M. (1988) Expression of the proliferation markers Ki67 and transferrin receptor by human trophoblast populations. J Reprod Immunol, 14, 291–302.

48. Fitzgerald, J.S., Poehlmann, T.G., Schleussner, E. and Markert, U.R. (2008) Trophoblast invasion: the role of intracellular cytokine signalling via signal transducer and activator of transcription 3 (STAT3). Human Reproduction Update, 14, 335–344.

49. Fang, Y., Feng, X., Xue, N., Cao, Y., Zhou, P. and Wei, Z. (2020) STAT3 signaling pathway is involved in the pathogenesis of miscarriage. Placenta, 101, 30–38.

50. Marzioni, D., Piani, F., Di Simone, N., Giannubilo, S.R., Ciavattini, A. and Tossetta, G. (2025) Importance of STAT3 signaling in preeclampsia (Review). Int J Mol Med, 55.

51. Matsubara, K., Higaki, T., Matsubara, Y. and Nawa, A. (2015) Nitric oxide and reactive oxygen species in the pathogenesis of preeclampsia. Int J Mol Sci, 16, 4600–4614.

52. Wang, J., Zhang, P., Liu, M., Huang, Z., Yang, X., Ding, Y., Liu, J., Cheng, X., Xu, S., He, M. et al. (2023) Alpha-2-macroglobulin is involved in the occurrence of early-onset pre-eclampsia via its negative impact on uterine spiral artery remodeling and placental angiogenesis. BMC Med, 21, 90.

53. Lyall, F., Robson, S.C. and Bulmer, J.N. (2013) Spiral Artery Remodeling and Trophoblast Invasion in Preeclampsia and Fetal Growth Restriction. Hypertension, 62, 1046–1054.

54. Marshall, E.A., Stewart, G.L., Sage, A.P., Lam, W.L. and Brown, C.J. (2019) Beyond sequence homology: Cellular biology limits the potential of XIST to act as a miRNA sponge. PLoS One, 14, e0221371.

55. Leucci, E., Patella, F., Waage, J., Holmstrøm, K., Lindow, M., Porse, B., Kauppinen, S. and Lund, A.H. (2013) microRNA-9 targets the long non-coding RNA MALAT1 for degradation in the nucleus. Sci Rep, 3, 2535.

56. Wu, F., Sun, G., Nai, Y., Shi, X., Ma, Y. and Cao, H. (2024) NUP43 promotes PD-L1/nPD-L1/PD-L1 feedback loop via TM4SF1/JAK/STAT3 pathway in colorectal cancer progression and metastatsis. Cell Death Discov, 10, 241.

57. Vitoratos, N., Economou, E., Iavazzo, C., Panoulis, K. and Creatsas, G. (2010) Maternal serum levels of TNF-alpha and IL-6 long after delivery in preeclamptic and normotensive pregnant women. Mediators Inflamm, 2010, 908649.

58. Tomimatsu, T., Mimura, K., Matsuzaki, S., Endo, M., Kumasawa, K. and Kimura, T. (2019) Preeclampsia: Maternal Systemic Vascular Disorder Caused by Generalized Endothelial Dysfunction Due to Placental Antiangiogenic Factors. International Journal of Molecular Sciences, 20, 4246.

59. Papapanagiotou, A., Daskalaki, M.A., Gargalionis, A.N., Margoni, A., Domali, A., Daskalakis, G. and Papavassiliou, A.G. (2025) The Role of Angiogenetic Factors in Preeclampsia. International Journal of Molecular Sciences, 26, 10431.

60. Meekins, J.W., Pijnenborg, R., Hanssens, M., McFadyen, I.R. and van Asshe, A. (1994) A study of placental bed spiral arteries and trophoblast invasion in normal and severe pre-eclamptic pregnancies. Br J Obstet Gynaecol, 101, 669–674.

61. Whitley, G.S., Dash, P.R., Ayling, L.J., Prefumo, F., Thilaganathan, B. and Cartwright, J.E. (2007) Increased apoptosis in first trimester extravillous trophoblasts from pregnancies at higher risk of developing preeclampsia. Am J Pathol, 170, 1903–1909.

62. Hetzer, M.W. (2010) The nuclear envelope. Cold Spring Harb Perspect Biol, 2, a000539.

63. D’Angelo, M.A., Gomez-Cavazos, J.S., Mei, A., Lackner, D.H. and Hetzer, M.W. (2012) A change in nuclear pore complex composition regulates cell differentiation. Dev Cell, 22, 446–458.

64. Köhler, A. and Hurt, E. (2010) Gene regulation by nucleoporins and links to cancer. Mol Cell, 38, 6–15.

65. Vaughan, J.E. and Walsh, S.W. (2012) Activation of NF-κB in placentas of women with preeclampsia. Hypertens Pregnancy, 31, 243–251.

66. Kagoya, Y., Yoshimi, A., Kataoka, K., Nakagawa, M., Kumano, K., Arai, S., Kobayashi, H., Saito, T., Iwakura, Y. and Kurokawa, M. (2014) Positive feedback between NF-κB and TNF-α promotes leukemia-initiating cell capacity. J Clin Invest, 124, 528–542.

67. Parrish, M.R., Murphy, S.R., Rutland, S., Wallace, K., Wenzel, K., Wallukat, G., Keiser, S., Ray, L.F., Dechend, R., Martin, J.N. et al. (2010) The effect of immune factors, tumor necrosis factor-alpha, and agonistic autoantibodies to the angiotensin II type I receptor on soluble fms-like tyrosine-1 and soluble endoglin production in response to hypertension during pregnancy. Am J Hypertens, 23, 911–916.

68. Nakada, E., Walley, K.R., Nakada, T., Hu, Y., von Dadelszen, P. and Boyd, J.H. (2009) Toll-like receptor-3 stimulation upregulates sFLT-1 production by trophoblast cells. Placenta, 30, 774–779.

69. Seki, H., Matuoka, K., Inooku, H. and Takeda, S. (2007) TNF-alpha from monocyte of patients with pre-eclampsia-induced apoptosis in human trophoblast cell line. J Obstet Gynaecol Res, 33, 408–416.

