## Supplementary Information for "LncRNA *BCAR4* Safeguards Trophoblast Functions Through Sequestration of miR-100-3p"

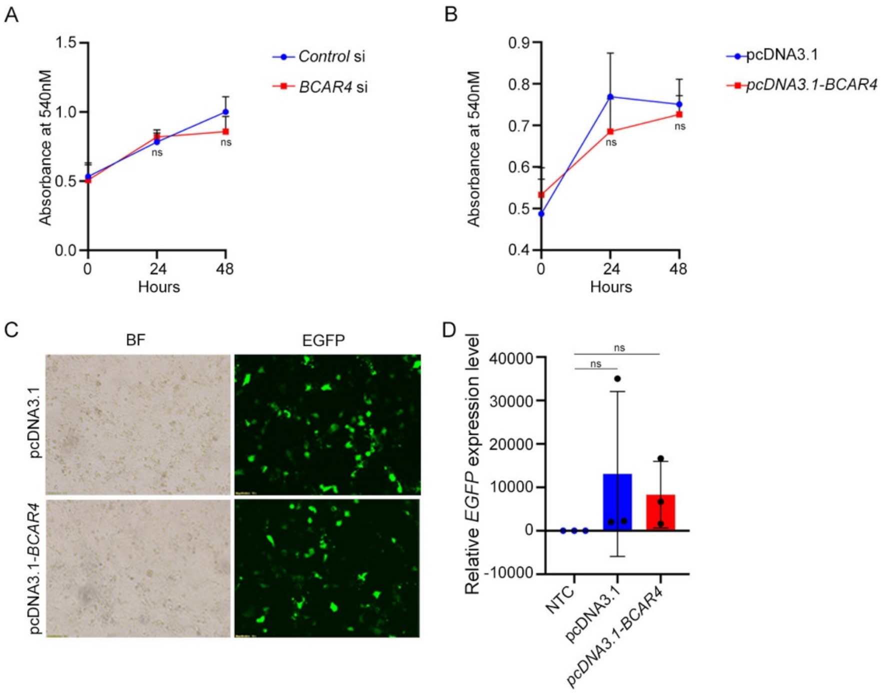


**Figure S1. *BCAR4* knockdown and overexpression do not exhibit cytotoxicity.**

(A-B) MTT assay after 24 h and 48 h of transfection with (A) either siRNA specific for *BCAR4* lncRNA or (B) the *BCAR4*-overexpressing pcDNA3.1-BCAR4 plasmid does not show a significant effect on cell cytotoxicity compared to the respective controls transfected into JEG-3 cells. Data represented are the average of three biological replicates. (C) EGFP expression in live cells after plasmid transfection indicates successful transfection. (D) qRT-PCR detection of *EGFP* expression in JEG-3 cells transfected with control pcDNA3.1 and overexpressed *BCAR4* pcDNA3.1-BCAR4 compared to non-transfected cells. Data are represented as the mean ± SD of three biological replicates. Each dot represents one biological replicate.

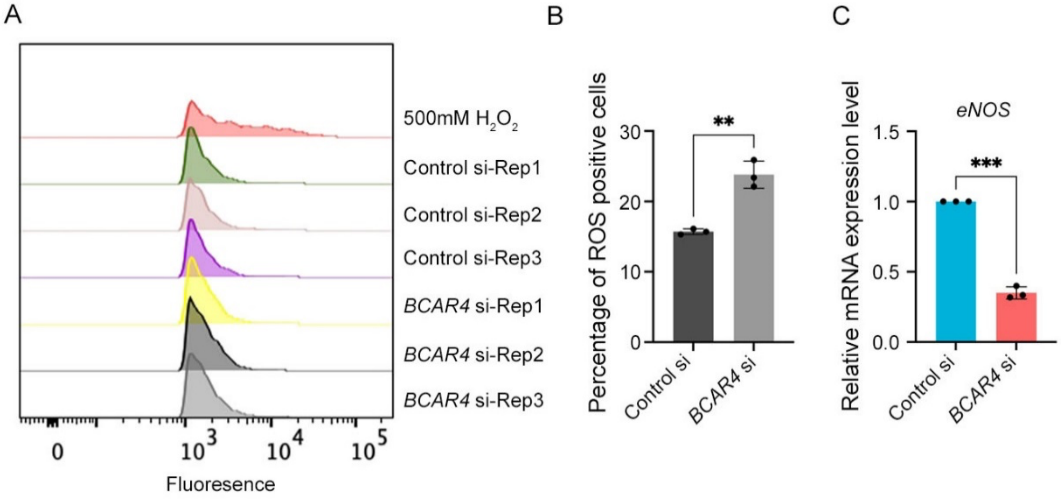


**Figure S2. Analysis of intracellular ROS and *eNOS* levels after knocking down *BCAR4* in JEG-3 cells.**

(A) Intracellular ROS production in JEG-3 cells was measured using DCFH-DA staining followed by flow cytometry. Representative FITC fluorescence histograms show the distribution of ROS levels in control and treated cells from n=3 independent biological replicates, including one positive control, 500 nM $H_2O_2$-treated cells. (B) The percentage of ROS-positive cells for each treatment was quantified using the defined FITC-positive gate. The graph represents data from three independent replicates (n=3). Error bars represent the mean ± SD. (C) qRT-PCR detection of relative expression of *eNOS* either after depletion or overexpression of *BCAR4* compared to respective controls. Data are represented as the mean of all three biological replicates ± SD. Each dot represents one biological replicate. A two-tailed unpaired t-test was used to calculate the *P* values (**P* value <0.05, ***P* value <0.01, ****P* value <0.001, ns=not significant).

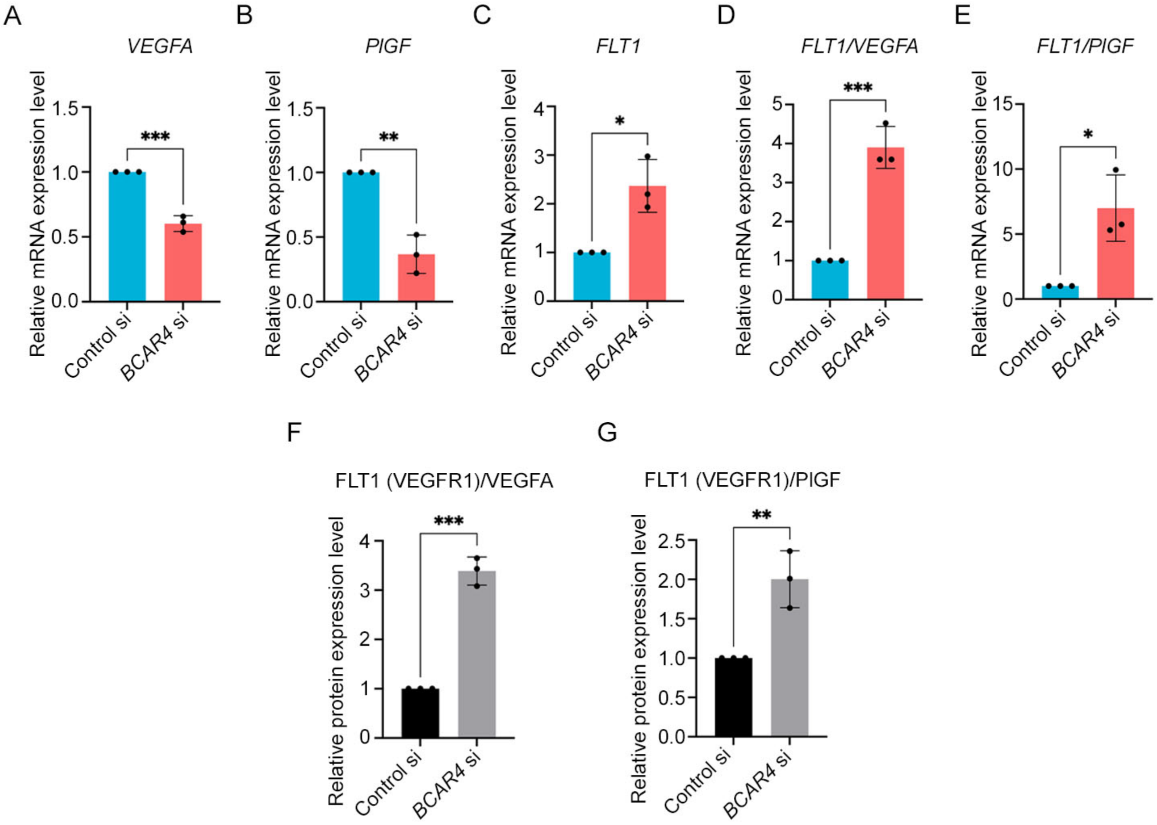


**Figure S3. *BCAR4* regulates expression of angiogenic markers.**

(A) After knocking down *BCAR4,* qRT-PCR shows the mRNA expression levels of angiogenic markers *VEGFA*, (B) *PlGF* (C) *FLT1* (D) *FLT1*/*VEGFA* (E) *FLT1*/*PlGF*, and protein expression levels of (F) FLT1 (VEGFR1)/VEGFA, (G) FLT1 (VEGFR1)/PlGF. Data are represented as the mean ± SD of three biological replicates (n=3). *$P$ value $<0.05$, **$P$ value $<0.01$, ***$P$ value $<0.001$, ns=no significant (two-tailed unpaired t-test).

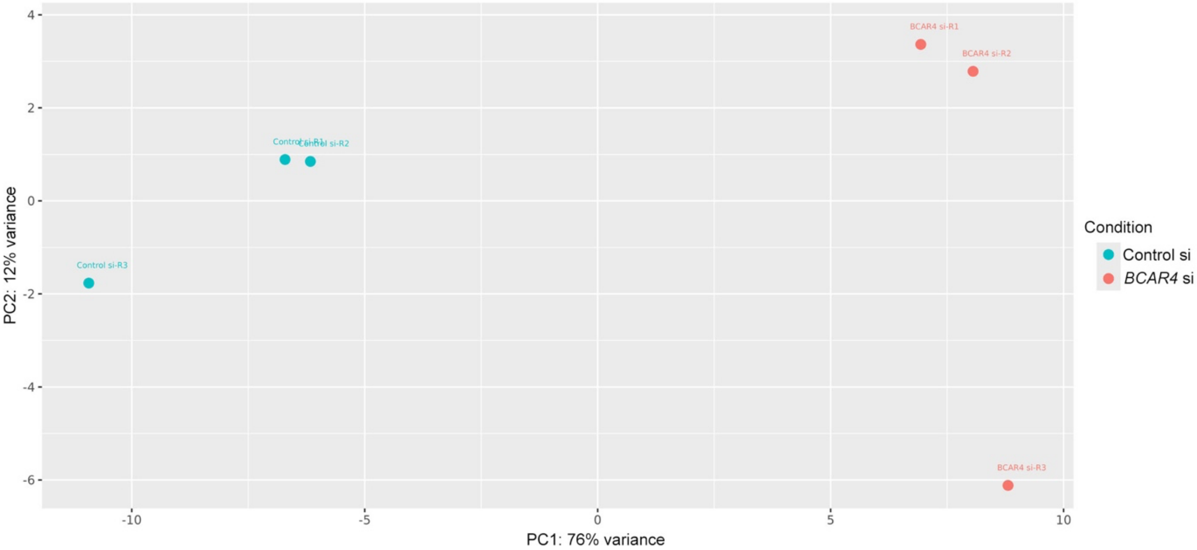


**Figure S4. Comprehensive analysis of total RNA-seq.**

Principal component analysis (PCA) of two groups (Control si and *BCAR4* si) based on normalized overall transcript reads. Each group has three biological replicates representing as (R1-R3).

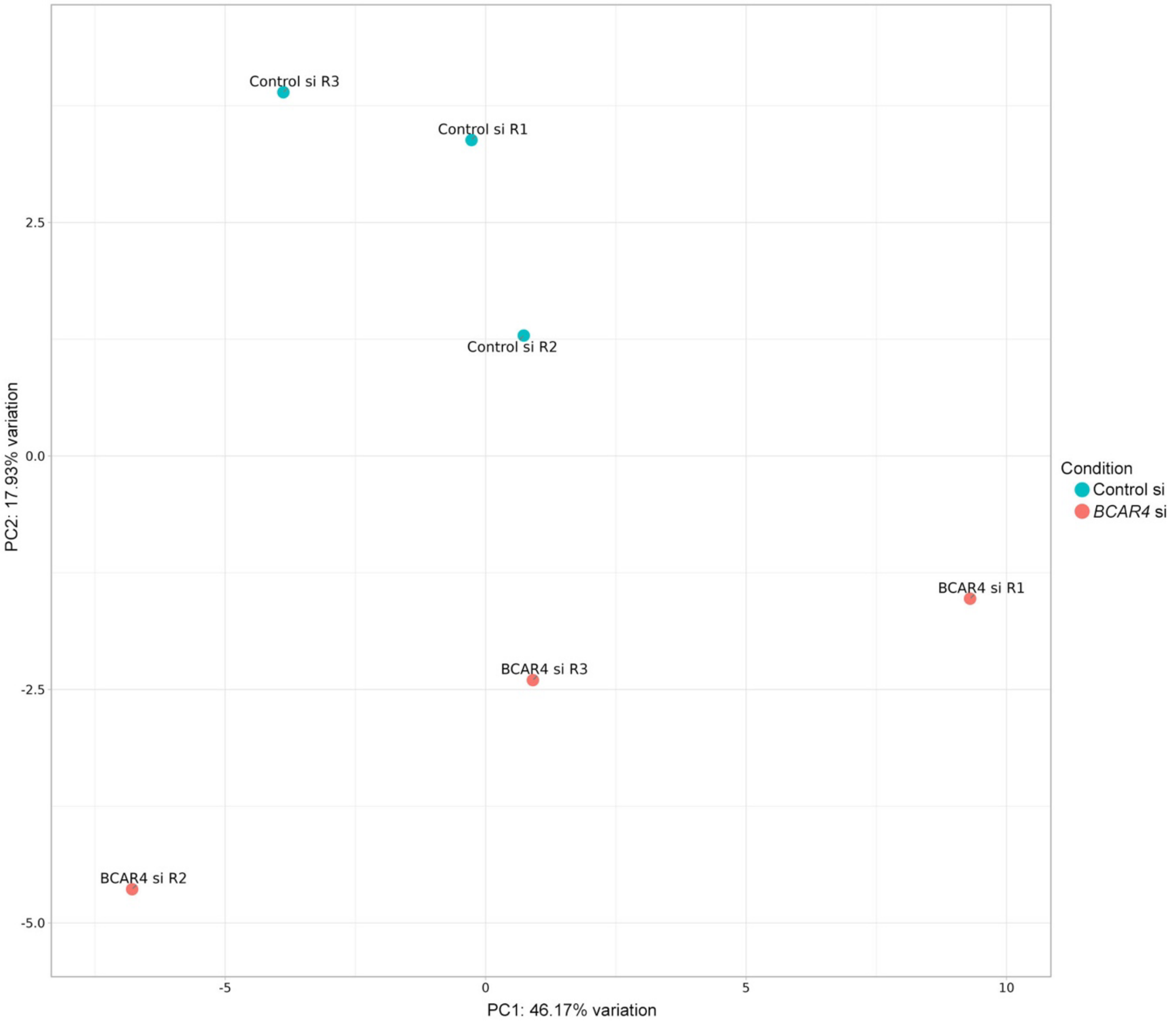


**Figure S5. Comprehensive analysis of miRNA-seq.**

PCA is performed using all miRNAs identified as differentially expressed in *BCAR4* si as predictors, compared with the control state. Each group is represented by a different colour, and each has three biological replicates (R1-R3).

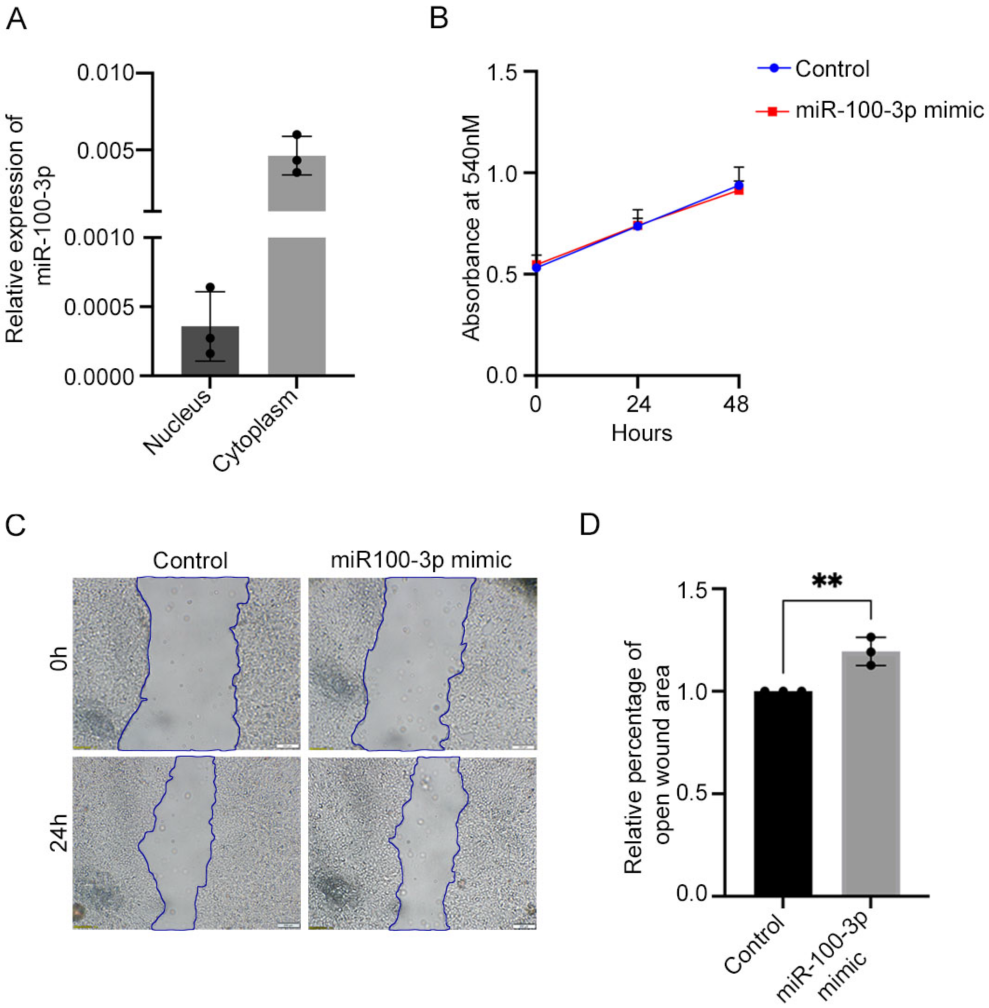


**Figure S6. Localisation of miR-100-3p in subcellular fractions and the effect of miR-100-3p in the MTT assay and wound healing assay.**

(A) miR-100-3p was detected in both the nucleus and cytoplasm of JEG-3 cells by qRT-PCR. (B) The MTT assay shows no significant cytotoxicity at 24 h or 48 h after transfection with either the control or the miR-100-3p mimic in JEG-3 cells. (C) Wound healing assay after transfecting the control miR-100-3p mimic in JEG-3 cells at 0 h and 24 h. (D) The graph shows the relative percentage of open wound area after transfection from three independent biological replicates (n=3), and the error bars indicate the mean ± SD. An unpaired t-test (two-tailed) was used to calculate *P* values (**P* value <0.05, ***P* value <0.01, ****P* value <0.001, ns=not significant).

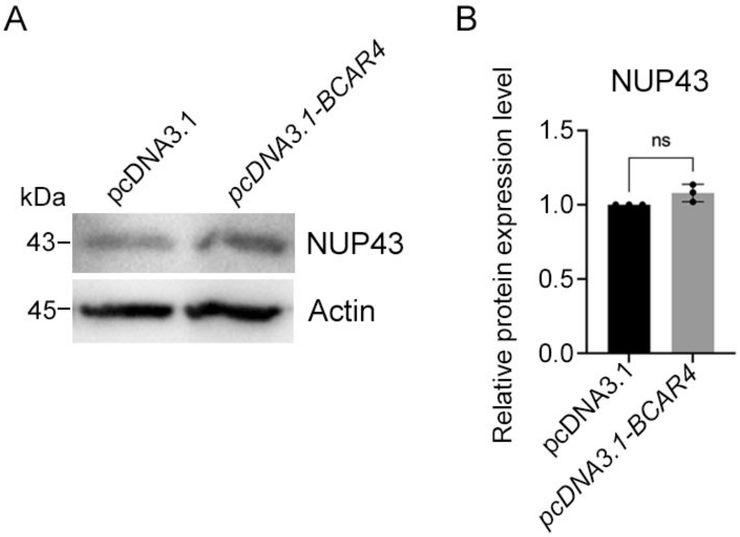


**Figure S7. Overexpression of *BCAR4* does not alter the expression level of the NUP43 protein.**

(A) Western blotting of NUP43 after transfection of pcDNA3.1 and pcDNA3.1-BCAR4 in JEG-3 cells. (B) Relative protein expression from three biological replicates (n=3). Data are represented as the mean of all three biological replicates ± SD. Each dot represents one biological replicate. A two-tailed unpaired t-test was used to calculate *P* values (**P* value <0.05, ***P* value <0.01, ****P* value <0.001, ns=not significant).

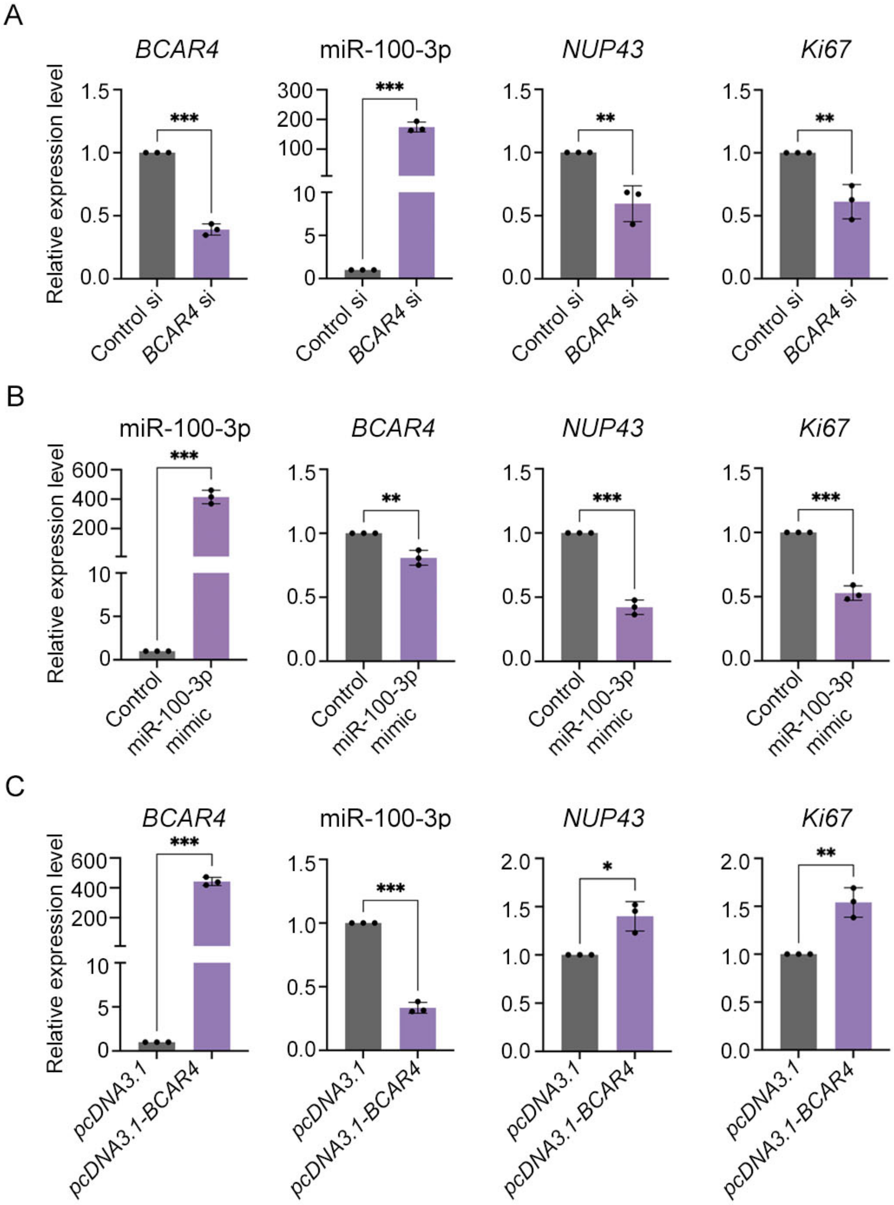


**Figure S8. *BCAR4* lncRNA regulates miR-100-3p to target *NUP43* in BeWo cells.**

(A) After *BCAR4* knockdown, (B) after overexpression of miR-100-3p, and (C) after overexpression of *BCAR4* in BeWo cells, qRT-PCR shows the mRNA expression levels of *BCAR4* lncRNA, miR-100-3p, NUP43 and Ki67. Data are represented as the mean of all three biological replicates ± SD. Each dot represents one biological replicate. Two-tailed unpaired t-test was used to calculate *P* value (*$P$ value $<0.05$, **$P$ value $<0.01$, ***$P$ value $<0.001$, ns=not significant).
