## Supplementary Table S3 for "LncRNA *BCAR4* Safeguards Trophoblast Functions Through Sequestration of miR-100-3p"

**Supplementary Table S3:** List of Primers.

| S.L No. | Gene name | Forward primer | Reverse primer |
| --- | --- | --- | --- |
| 1 | BCAR4 | CCCAACCGGGACTTGAGTTA | GGGTGGGGATAGTGATTGCC |
| 2 | Ki67 | CATGGATGACGCTGTGAGAA | GGAGCCAGGTGACATCATAAA |
| 3 | STAT3 | AGGGTACATCATGGGCTTTATC | CTTACCGCTGATGTCCTTCTC |
| 4 | VEGFA | ATCCGCATAATCTGCATGGT | TCTTCAAGCCATCCTGTGTG |
| 5 | FLT-1 | TATGGTTAAAAGATGGGTTACCTGCG | CCTTCGTAAATCTGGGGTTTCAC |
| 6 | PLGF | CTGGCTTCTCTCTCTTTCTCTCAC | CACCCGGCTCGTGTATTTAT |
| 7 | HPRT | GCTATAAATTCTTTGCTGACCTGCTG | AATTAACTTTTATGTCCCCTGTTGACTGG |
| 8 | NUP43 | GTCCCAAGATCCTGTAGCGA | ATGCGAAGTTTGTGTCCCAG |
| 9 | IP05 | CTGCTGAAGAGGCTAGACAAATG | TCTGCCGCAATATCACAAACTT |
| 10 | MAPK10 | CTTCCCAGATTCCCTCTTCC | GCTGGGTCATACCAGACGTT |
| 11 | C-Jun | GGAGGGAGGTTTGTGAGAGC | ACAAACAACACTGGGCAGGA |
| 12 | B2M | GATGAGTATGCCTGCCGTGT | TGGGATGGGACTCATTCAGG |
| 13 | Canx | AGAGGGACAGGGCGTTAAAA | CTAATCGCATGACCTTGGGC |
| 14 | TAPBP | GTCGAATTCACCATCCCAGC | CCCAAGCAGAAGAAAGGCAG |
| 15 | TNF | AATAGGCTGTTCCCATGTAGC | AGAGGCTCAGCAATGAGTGA |
| 16 | IL6 | GGAGACTTGCCTGGTGAAA | CTGGCTTGTTCCTCATACTC |
| 17 | IL1A | GCAAGACTACTGGGTGTGCT | AGGCTCAGTACATGCTCAGC |
| 18 | TLR3 | CCCTTTGATTGCACGTGTGA | GAGGTGGAGTGTTGCAAAGG |
| 19 | NfKB | TGGAAGCACGAATGACAGAG | CCTTCTGCTTGCAAATAGGC |
| 20 | eNOS | CCTCGTCCCTGTGGAAAGAC | TGCTTCATGAAAGAGGCCGT |
| 21 | EGFP | GCACAAGCTGGAGTACAACTA | CGATGTTGTGGCGGATCTT |
| 22 | H3 | GTCATGGCTCGCACTAAGCAA | GCTGCCTTAGTGGCCAACTG |
| 23 | TUBA1A | CGGGAAAACATGCGTGAGT | TAGAGCTCCCAGCAGGCATT |
| 24 | TUBB3 | AGTATGAGGGAGATCGTGCACAT | TCACTGATGACTTCCCAGAACTTG |
| 25 | miR-100-3p | GGCCAAGCTTGTATCTATAGG | GTCGTATCCAGTGCAGGGTCCGAGGTATTCGCACTGGATACGACCATACC |
| 26 | U6 | CTCGCTTCGGCAGCACAT | TTTGCGTGTCATCCTTGCG |
| 27 | U6 (SL) | GTCGTATCCAGTGCAGGGTCCGAGGTATTCGCACTGGATACGACAAAATATGGAACGCTT |  |
| 28 | URP | CCAGTGCAGGGTCCGAGGTA |  |
| 29 | NUP43_WT-Clone | ATGCGCACTAGTGAAGAAGCAGTACTTTTTTGTC | GACTAAGAGCTCCTTCTACGAAAAAAGATGTCT |
| 30 | NUP43-Mut | CAAAAGACCG AATTGAAATC A CGAACAGA C TTCCCAGTAG GTCTCTGTC | GACAGAGACCTACTGGGAAGTCTGTTCGTGATTTCAATTCGGTCTTTTG |
