## Supplementary Table S4 for "LncRNA *BCAR4* Safeguards Trophoblast Functions Through Sequestration of miR-100-3p"

**Supplementary Table S4:** List of antibodies used for Western blots.

| **S.No.** | **Antibody** | **Dilution for WB** | **Resources** |
| --- | --- | --- | --- |
| 1 | Rb mAb Ki67 | 1:500 | Abcam, UK (AB16667) |
| 2 | Ms mAb STAT3 | 1:1000 | CST, USA (124H6) |
| 3 | Rb mAb VEGFA | 1:1000 | Abcam, UK (Ab51745) |
| 4 | Rb mAbVEGFR1 | 1:500 | Abcam, UK (32152) |
| 5 | Rb pAb PLGF | 1:1000 | Abcam, UK (196666) |
| 6 | Ms mAb NUP43 | 1:1000 | Origene, USA (TA807562) |
| 7 | Rb mAb beta-Actin | 1:1000 | CST, USA (137E5) |
| 8 | Gt anti-Ms IgG(H+L), HRP- conjugated | 1:5000 | Invitrogen, USA (RK244131) |
| 9 | Gt anti-Rb IgG (H+L), HRP- conjugated | 1:10,000 | Invitrogen, USA (TB266137) |
